# A virtual screening pipeline for ultra-large library ranking based on Boltz-2 scoring

**DOI:** 10.64898/2026.12.18.775133

**Authors:** Artem Lennoi, Kira Korelskaia, Gregory Sinenka, Marco Cecchini

**Author notes:** To whom correspondence may be addressed. (G.S.) or (M.C.). A.L. and K.K. contributed equally to this work.

## Abstract

AI-based co-folding methods like Boltz-2 were shown to improve ligand prioritization but remain too expensive for navigating ultra-large chemical spaces. We present BoltzDock that combines docking-generated poses by UniDock with Boltz-2 affinity predictions, and then couple it to a one-shot machine learning model for scaling ultra large. In retrospective benchmarks across six targets from the Large-Scale Docking (LSD) database, BoltzDock achieved threefold higher enrichment within the top 1% of million-compound libraries compared to UniDock, while being 38-fold faster than Boltz-2. Upon training on hundreds to thousands explicitly scored compounds, BoltzDock surrogate models were shown to approach the original oracle’s classification performance, while reducing the number of direct BoltzDock evaluations by more than two orders of magnitude. Albeit more expensive, BoltzDock re-scoring of the surrogate-model predictions improved early enrichment further. When applied to AmpC β-lactamase semi-prospectively, a surrogate model trained on 10,000 BoltzDock scores could rank 1.47 billion compounds in less than one day and achieved approximately eightfold higher enrichment in the top 1% than an equivalent UniDock-trained model. Among experimentally tested AmpC compounds, the BoltzDock surrogate distinguished inhibitors with Kᵢ <10 µM with a ROC-AUC of 0.915, compared to 0.799 for the original scorer. These results establish a practical route to billion-scale chemical libraries prioritization with Boltz-2-informed scoring.

## Introduction

Virtual screening is widely used to prioritize compounds for experimental testing, thereby reducing the cost and duration of early-stage drug discovery [Kitchen 2004; Lionta 2014]. Its scope has expanded rapidly with the emergence of make-on-demand libraries containing hundreds of millions to billions of synthetically accessible molecules [Sadybekov 2023]. Prospective studies have shown that docking such ultra-large libraries allows to identify potent ligands with novel chemotypes, demonstrating that increasing library size can provide genuine experimental value rather than merely adding redundant chemical information [Lyu2019; Liu2025; Gorgulla2020; Sadybekov2022; Brezinova 2026]. The recently established Large-Scale Docking (LSD) database further provides docking rankings and experimental results across multiple pharmaceutically relevant targets, enabling systematic development and retrospective evaluation of methods intended for this scale [Hall 2025].

The expansion of the accessible chemical space, nevertheless, generates a substantial computational and methodological challenge. Only a minute fraction of an ultra-large library can ultimately be synthesized and tested, making accurate ranking, and particularly enrichment near the top of the ranking, essential. Molecular docking remains the principal method for screening chemical libraries at this scale [Bender 2021]. GPU-accelerated implementations such as UniDock can process millions of molecules efficiently [Yu2023], but the approximate nature of their scoring function limits ranking accuracy. In principle, more sophisticated rescoring could be used to improve ligand prioritization. However, the computational cost of rescoring often precludes exhaustive applications to ultra-large libraries. Moreover, a recent retrospective analysis of ten ultra-large docking hit lists showed that none among eight popular rescoring methods could robustly distinguish known binders from experimentally inactive compounds across all assays [Sindt2025].

Machine learning (ML) has recently offered alternative strategies for increasing the virtual-screening throughput. KarmaDock uses geometric deep learning to generate, refine, and score protein–ligand poses within a unified framework [Zhang 2023]. Foundational models like LigUnity avoid explicit protein–ligand docking by learning a shared representation of protein pocket and ligands for ultra-rapid, affinity-based ranking [Feng 2025]. These developments broaden the range of methods applicable to ultra-large libraries, although achieving both throughput and early enrichment across diverse targets remains challenging. Other strategies avoid exhaustive library evaluation by exploring only a fraction of chemical space. ML-guided approaches such as Deep Docking [Gentile2022] and the regression-based active-learning framework of Marin et al. [Marin 2024] train surrogate models on explicitly docked subsets and iteratively select additional compounds for docking. SpaceDock follows a distinct reaction-based strategy: chemical reagents are docked first and compatible pairs are subsequently connected within the binding site to generate synthesizable products [Sindt 2024]. These approaches show that ultra-large chemical spaces can be searched without evaluating every molecule, but they inherit the limitations of conventional docking scores and depend on the combinatorial structure of reaction-defined libraries.

In this context, AI co-folding strategies like Boltz-2, which embed an affinity-prediction component aimed at estimating the strength of the protein-ligand interaction, represent a particularly appealing rescoring strategy. In the original publication, the authors reported that Boltz-2 affinity predictions approach the accuracy of free-energy perturbation (FEP), i.e. the golden standard for binding affinity predictions in pharmaceutical research [Wang2015], while being roughly 1000-fold faster [Passaro2025]. Recently, by comparing performances of rescoring methods of different nature and level of sophistication, we have shown retrospectively that Boltz-2 was by far the best ligand classifier [Cecchini 2026]. Consistent with this observation, Bret and co-workers demonstrated strong performance of Boltz-2 for the classification of compounds selected from docking hit lists [Bret 2026].

In our previous analysis, the enrichment produced by Boltz-2 was estimated to be two- to four-fold greater than that obtained with conventional docking [Cecchini 2026]. This estimate, however, was derived from small datasets containing only 1,000 compounds and in conditions that could disadvantage docking; i.e., the known experimental ligands were mixed into an otherwise unlabeled molecular background. Such a design is useful for rapid method comparison but it remains artificial. The resulting benchmark therefore cannot establish the relative advantage of Boltz-2 over conventional docking when the method is applied to libraries containing hundreds of thousands, millions, or billions of compounds. More importantly, the increased ranking performance of Boltz-2 comes at a prohibitive computational cost; i.e. Boltz-2 predictions remain approximately three to four orders of magnitude slower than latest-generation docking [Cecchini 2026]. The central challenge for drug discovery is therefore not to demonstrate that Boltz-2 can rank ligands more effectively than docking, but how to transfer its improved ranking performance to an ultra-large chemical space without evaluating every molecule directly. Recent developments like Boltzina attempted to address this limitation by bypassing co-folding and applying the Boltz-2 affinity module to docking-generated poses by AutoDock Vina [Furui 2025]. The results demonstrate that Boltz-2-based screening can be accelerated by one order of magnitude, although explicit affinity evaluation is required for every single rescored compound.

Here, we address the challenge by a two-level acceleration strategy. First, we introduce BoltzDock, in which ligand poses are efficiently generated by UniDock and evaluated using the Boltz-2 affinity head. Second, we train a machine-learning model based on a one-shot acquisition of a small and randomly selected subset of compounds scored explicitly by BoltzDock and use it to predict the remainder of the library. We benchmarked this approach on six targets extracted from LSD. First, we compared conventional docking performance with KarmaDock, LigUnity, Boltzina, Boltz-2 and BoltzDock on 100,000-compound datasets. Second, we extended our experiments to one-million compound datasets to assess BoltzDock performances at larger scales and explored the budget required for training ML surrogate models to convergence across three orders of magnitude library sizes. Last, we applied the BoltzDock+ML pipeline for ranking 1.47 billion compounds from the AmpC dataset and show that the synergistic combination of Boltz-like scoring with machine learning opens to billion-compound rankings per day. This design allows us to assess the relative enrichment of Boltz-like scoring over docking under realistic screening conditions and demonstrate how such an advantage can be made computationally accessible at the scale of contemporary chemical libraries.

## Material and Methods

### LSD datasets

Retrospective analyses of virtual-screening performances were carried out using six datasets from LSD [Hall2025] that overlap with ULVSH [Sindt 2025] and were examined in our previous study [Cecchini2026]. They include four GPCRs, one transporter, and one non-GPCR membrane receptor. These datasets contain approx. from 20M to 0.5B small molecules with docking scores and include dozens to hundreds of experimentally active compounds (Table 1). In addition, one semi-prospective benchmark was performed using the AmpC β-lactamase dataset from LSD [Liu2025], which is not part of ULVSH and contains 1.47B compounds including 286 true binders (Table 1). In total, six-plus-one large-scale datasets from LSD were considered in this study.

**Table 1.** Overview of the datasets considered in this study. The target ID, the number of docking scores and the number of experimentally active compounds are given. Screening-library sizes are from LSD [Hall 2025]. For SERT, the 20 mixed-in actives were taken from the curated experimental hit list by Sindt et al [Sindt2025].

| **Target** | **ID** | **Docking scores** | **No. of Actives** |
|---|---|---|---|
| Alpha2AR | ADRA2B | 30,518,811 | 21 |
| CB1R | CNR1 | 18,992,691 | 16 |
| D4 | DRD4 | 138,312,677 | 80 |
| MT1R | MTR1A | 40,376,489 | 14 |
| SERT | SC6A4 | 246,614,514 | 20 |
| Sigma2 | SGMR2 | 468,639,651 | 201 |
| AmpC | AmpC | 1,468,863,695 | 286 |

### BoltzDock

BoltzDock combines GPU-accelerated molecular docking by UniDock [Yu 2023] with Boltz-2 affinity predictions [Passaro 2025]. The docking software generates one or more ligand binding poses, whose affinity is predicted by Boltz-2 based on the docking coordinates. The docking and affinity predictions are then combined into a consensus score for ranking.

Each protein target was prepared using a Boltz-2 YAML file containing the protein sequence (FASTA) and one reference ligand (SMILES). An initial Boltz-2 calculation with a randomly selected true binder from the LSD dataset was carried out to predict the 3D structure of the complex by co-folding. The resulting receptor coordinates and affinity-model input (i.e., structural metadata with target-specific MSA/template context) were then reused for every compound in the library. The co-folded ligand was used for the definition of the binding site as a cubic box of 20 Å by side around its centroid. The 3D coordinates of the receptor were kept fixed throughout the screening.

Ligands to be screened were provided in SMILES format. Corresponding three-dimensional conformers were generated using RDKit ETKDGv3 (Experimental Torsion-angle Knowledge-based Distance Geometry v3) [Wang 2020] after addition of explicit hydrogens, followed by geometry optimization with MMFF (Merck Molecular Force Field) parameters when available, or UFF (Universal Force Field) parameters otherwise [Halgren 1996; Rappe1992]. The compounds were then docked into the receptor binding site by UniDock on GPUs using the Vina scoring function [Yu 2023]. Production calculations with UniDock used the detail search mode and retained only the highest-ranked pose per ligand. The docking results were then postprocessed by the Boltz-2 affinity head in the `scoring-only` mode using `affinity_probability_binary` values for scoring. Production calculations with Boltz-2 used one recycling step, 200 sampling steps, and one diffusion sample. For the final ranking, the docking score and the predicted affinity probability were then combined into a single consensus score using equal weights, as

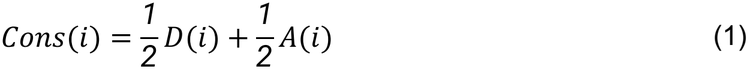

with the docking score (*D_i_*) and the affinity probability (*A_i_*) per ligand normalized over the entire dataset as

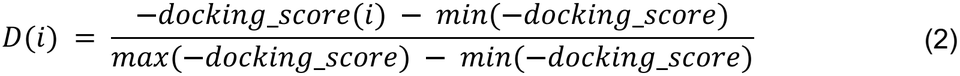

and

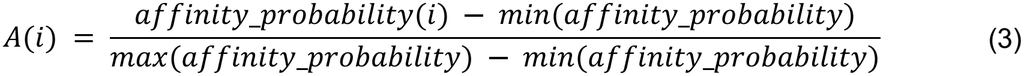

For large-scale calculations (e.g. 1M or 10M compounds), the library was split into batches, which were distributed across multiple GPUs. Every batch used the same prepared receptor, docking box and Boltz-2 affinity input. Batch-level outputs were subsequently merged before calculation of the final consensus ranking.

### Docking Methods

Docking studies were carried out using physics-based methods, ML-based methods, and foundational models. The experimental reference structures for the six benchmark targets were taken from the PDB: 6K41 (ADRA2B), 5XR8 (CNR1), 5WIU (DRD4), 6PS8 (MTR1A), 6DZZ (SC6A4), and 7MFI (SGMR2). For screening, ligands were collected as SMILES, converted into 3D molecular structures using RDKit ETKDGv3 (Experimental Torsion-angle Knowledge-based Distance Geometry v3) upon addition of explicit hydrogens using Chem.AddHs (hydrogen placement followed the valence and formal charges encoded in the input SMILES), and their conformation optimized using MMFF (Merck Molecular Force Field) when parameters were available, or UFF (Universal Force Field) otherwise.

### AutoDock Vina

AutoDock Vina is a popular physics-based docking method that was used as a reference for conventional docking [Trott2010; Eberhardt2021]. Vina calculations were carried out using 3D coordinates of the receptor generated by an initial Boltz-2 co-folding. Ligands were docked in a 20×20×20 Å^3^ target-specific binding box centered on the co-folded ligand. The calculations used exhaustiveness equal to 8 and retained only the top-ranked pose. One CPU was allocated per docking calculation with up to 20 ligands processed concurrently. Compounds were ranked by docking energy from lowest to highest.

### Uni-Dock

Uni-Dock is a GPU-accelerated docking method [Yu2023]. Virtual screening by Uni-Dock used the same receptor structure as for AutoDock Vina, with a target-specific box centered on the reference ligand-binding site. UniDock calculations used the Vina scoring function and the `detail` search mode with exhaustiveness equal to 512, a maximum of 40 search steps, three refinement steps, and a 3 kcal/mol output energy range. Four GPUs processed ligand batches of up to 8,000 compounds, with four CPU preparation workers per GPU. Compounds were ranked by docking energy from lowest to highest.

### KarmaDock

KarmaDock is a machine-learned, pose-aware docking method [Zhang2023]. Virtual screening with KarmaDock was based on a separate ligand-graph preparation step followed by pose prediction and scoring. Residues within 12 Å from the crystallographic ligand were retained as part of the binding site. For screening, ligands SMILES were converted into one three-dimensional conformer by RDKit: hydrogens were added, the conformer was embedded, and its geometry optimized with MMFF94s [Halgren 1999]. The resulting conformer was placed at the crystallographic ligand’s centroid and randomly rotated for scoring. KarmaDock encodes protein and ligand graphs separately, then uses an E(n)-equivariant network [Satorras 2021] to update ligand atomic coordinates through three pose-refinement cycles. A mixture density network assigned a score by summing predicted protein–ligand atom-pair probabilities for pairs within 5 Å. The predicted pose was scored (karma_score) and ranked from highest to lowest. Screening used a batch size of 256 per GPU, with ligands divided between two GPUs.

### LigUnity

LigUnity is a pose-free, embedding-based screening method [Feng 2025]. For LigUnity screening, the same prepared receptor structures and crystallographic reference ligands used for KarmaDock defined the binding pockets. A receptor residue was retained in full if any of its atoms lay within 6 Å of a reference-ligand atom. For each screening SMILES, RDKit added hydrogens, generated up to two three-dimensional conformers with ETKDGv3, optimized them using MMFF94, and then removed hydrogens. The resulting ligand conformers and target pocket were encoded separately by the LigUnity pretrained pocket-ranking model. LigUnity’s ligand and pocket encoders were initialized from Uni-Mol [Zhou2023]. Ligand inference used a batch size of 4096. Screening ligands were distributed over two GPUs, and their outputs combined into a single ranking. LigUnity generates scores rather than poses. Each ligand received a score equal to the cosine similarity between its embedding and the target pocket embedding; higher scores were ranked higher.

### Co-folding Methods

#### Boltz-2

Boltz-2 (v2.2.1) was run using the boltz predict command-line interface. For each protein target, a multiple-sequence alignment (MSA) was computed once and then referenced in every ligand input (--use_`msa_server false`). Each ligand was submitted as a separate YAML input file containing the protein chain with a precomputed MSA, the ligand SMILES, an affinity property, and a `pocket_cutoff_multiplier` of 4.5. Default parameters including three recycling steps, 200 sampling steps, and five diffusion samples were used throughout the study. Boltz-2 predictions were run as SLURM array jobs using --accelerator gpu --devices 4, with 300 ligands per task. For the largest campaigns, batches were reduced to 50 ligands per task to avoid a distributed communication failure. To limit data storage, only the affinity JSON files were retained discarding all structural output. Co-folded compounds were ranked using both `affinity_probability_binary` and `affinity_pred_value`.

#### Boltzina

Boltzina is a faster, CPU-based Boltz-2-derived screening method that bypasses the computationally expensive co-folding step by using docking-generated poses as input [Furui2025]. For virtual screening, the coordinates of the receptor were extracted from an initial Boltz-2 calculation, reusing affinity-model inputs and protein embeddings for all screened compounds. Prepared ligand PDB files were docked with AutoDock Vina using standard setup (see above). Docked poses were combined with the receptor into a single mmCIF file for scoring by the Boltz-2 affinity head with default parameters; see above. Affinity scoring was distributed across two GPUs. The resulting `affinity_probability_binary` was used for ranking; i.e. the higher the probability, the higher the affinity.

### Machine Learning

Surrogate models to predict BoltzDock scores from molecular SMILES were built using a feed-forward deep neural network made of one input layer, two or three residual blocks depending on the size of the training set, and a tapered head yielding a single regression prediction (Figure 1). For each compound, the network takes a 4096-bit fingerprint vector as input, i.e. formed by the concatenation of Morgan fingerprints (radius=3, length=2048) with atom-pair fingerprints (length=2048), and yields the predicted oracle score in output [Rogers 2010; Carhart1985]. All residual blocks contain one linear layer followed by GELU activation with dropout along with a second linear layer whose output is combined with a linear bypass connection to preserve network gradients throughout the training. GELU activation was used to introduce non-linearity and a dropout of 10% to 40% applied to reduce network overfitting. Depending on the size of the training set, the number of residual blocks as well as the size of the layers per block may vary, so that the resulting surrogate models contain between 5M to 11M optimisable parameters; see Table S1.

**Figure 1.**
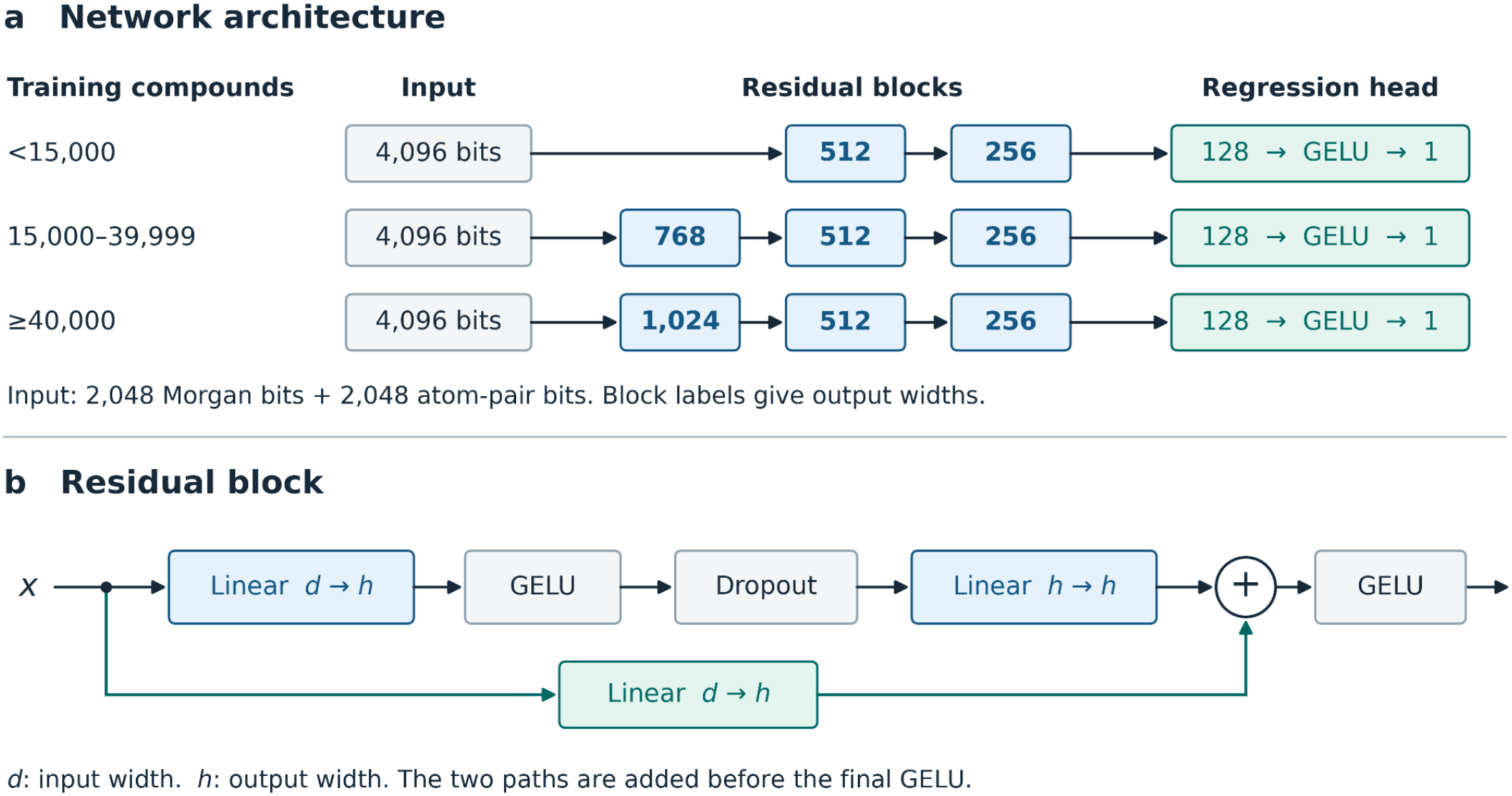
Architecture of the deep neural network used for training surrogate models throughout this work. The schematic was drawn using Python and Matplotlib.

Surrogate BoltzDock models were trained to minimize the mean-squared error (MSE) between predicted and true oracle predictions over 80 epochs based on a one-shot acquisition of pre-scored compounds. For training sets of 80,000 compounds or more, the loss was instead 0.7 × MSE + 0.3 × pairwise ranking loss (Table S1). Training was performed using the AdamW optimizer [Loshchilov2019] with a peak learning rate of 3×10^−4^, batch sizes of 512, and early stopping based on internal validation MSE loss with a patience of 15 epochs. The learning rate was increased during a five-epoch warm-up from 1/100 of its peak value and then reduced using a cosine decay schedule with weight-decay coefficient of 1×10^−5^. For the uniform-sampling controls and the billion-compound screen, training used up to 40 epochs, batches of 2,048 and two warm-up epochs. Early-stopping patience was six epochs below 10,000 training compounds and three otherwise. To increase the stability of results, the surrogate model predictions were obtained in a deep ensemble framework [Lakshminarayanan2017]. For this purpose, five identical networks were trained independently using the same training set but different initial weights. Regression outputs were then collected from each network and the predicted oracle score along with its uncertainty obtained from the mean and the standard deviation over the ensemble.

### Model validation

The classification performances of different scoring methods were quantified retrospectively from the analysis of the Receiver Operating Characteristic (ROC) curve by measuring the area under the curve, here ROC-AUC. In addition, to probe the ranking ability at different fractions of the hit list, enrichment factors at top x% were determined as

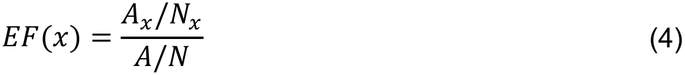

with *A_x_*/*N_x_* being the fraction of active compounds ranked in the top *x*% and *A*/*N* the fraction of active compounds in the whole dataset. In addition, to compare scoring methods, relative enrichments (RE) at top x%, defined as

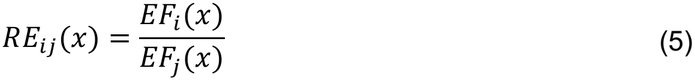

with *EF_i_*(*x*) and *EF*_j_(*x*) being the enrichment factor at top *x*% of methods *i* and *j*, were evaluated.

The computational efficiency of surrogate-model scoring was quantified from the minimum number of oracle predictions for training, here referred to as the minimum training budget, *B_oracle_*. Acceptable prediction accuracy was considered achieved when the surrogate ROC-AUC averaged across an ensemble of ten independently trained models minus one standard deviation reached or exceeded 98% of the original oracle ROC-AUC and remained at or above that threshold at every larger tested budget. Subtracting one standard deviation accounts for run-to-run variability when selecting the minimum training budget. The minimum training budget was then used to quantify the acceleration introduced by machine learning as

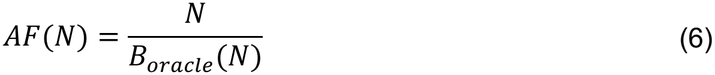

with *N* being the dataset size and *B_oracle_*(*N*) the minimum training budget for that size. The acceleration factor, *AF*, thus corresponds to the ratio between the number of direct oracle calculations for exhaustive dataset screening over that required to train a surrogate model and reach comparable classification performance.

## Results

### Boltz-2 vs docking

To quantify the Boltz-2 classification performance at conditions relevant for virtual screening, we considered six datasets from the Ligand Screening Database (LSD); see *Material*. We randomly extracted 100k compounds from each dataset and mixed them with true active compounds available from LSD. The resulting datasets, here referred to as 100k-mixed-in, are particularly significant because: i. They involve six pharmacologically relevant targets; ii. They were extracted from independent ultra-large docking campaigns; iii. They involve 100k compounds per target, which makes them statistically relevant; and iv. They emulate realistic virtual screening conditions with mixed-in known binders being 0.014% to 0.2% of the entire dataset.

The six datasets were prioritized using popular docking methods (AutoDock Vina and UniDock), a docking strategy based on machine learning (KarmaDock), a recent foundation model for virtual screening (LigUnity), and Boltz-2; see *Methods*. The ROC-AUC results in Table 2 show that: i. Boltz-2 scoring provides successful ligand classifications for all targets with a median ROC-AUC of 0.90; ii. physics-based docking (Vina and UniDock) fails in two out of six cases; iii. ML docking (KarmaDock) fails in three out of six; and iv. LigUnity fails in four out of six. In two datasets, Boltz-2 was on-par (MTR1A) or slightly poorer (CNR1) than conventional docking, but it was always better than any other machine-learning strategy. In addition, the results in Table 2 show that Boltz-2 scoring provides ligand classifications with >0.1-unit increase in ROC-AUC relative to physics-based docking, and >0.2-unit relative to machine-learning or foundation models. Most importantly, enrichment factors at different fractions of the hit list show that Boltz-2 scoring was 3-fold more enriching than conventional docking (Vina or UniDock) at top 1%, and 2-fold at 5%; see Figure 2A and Table S2.

**Figure 2.**
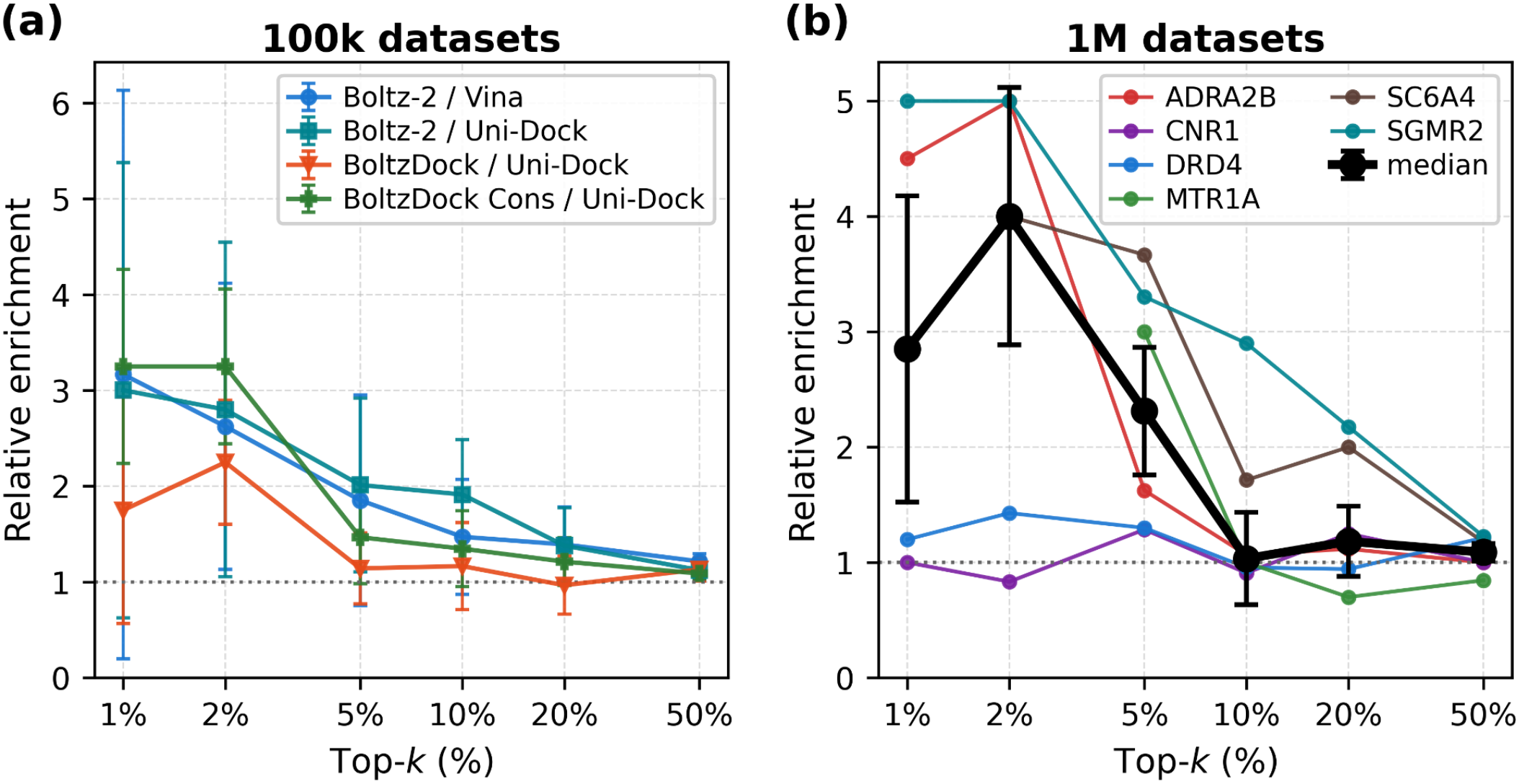
Relative enrichment of Boltz-2 and BoltzDock scoring over docking (i.e. Vina or UniDock). (a) The relative enrichment at different fractions of the hit list was quantified from the median over six 100k-mixed-in datasets from LSD (see *Material and Methods*). The results show that BoltzDock with consensus (BoltzDock Cons) is on par with Boltz-2 at the top 1% and 2%. (b) The relative enrichment of BoltzDock Cons over UniDock is shown for 10-fold larger datasets (1M-mixed-in). Boltz-Dock with consensus yields an early enrichment 3-fold stronger than docking (black thick line). At each cutoff, only targets for which both methods found at least one active were included. Error bars show the approximate standard error of the median across those targets (1.253 × SD/√n)

**Table 2.**
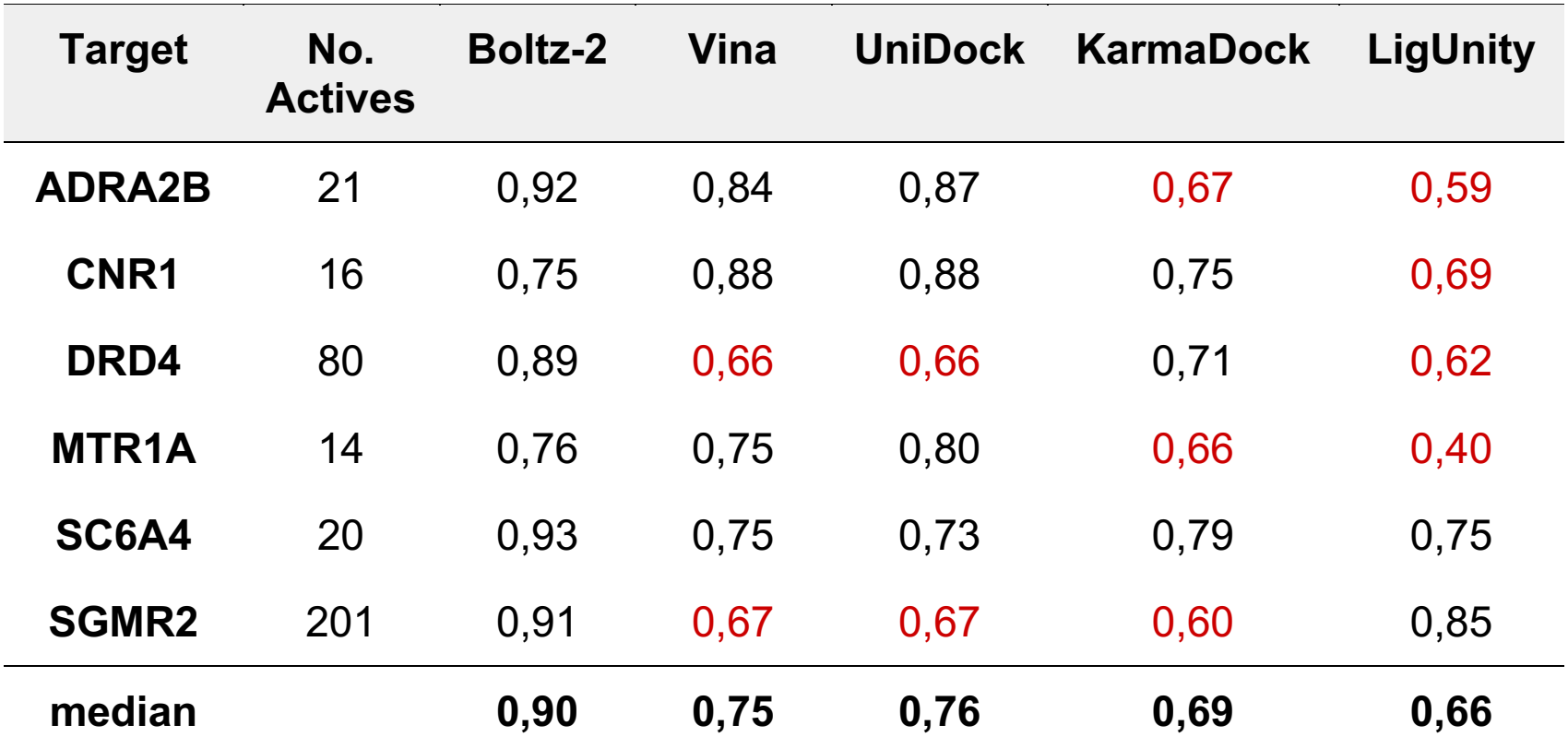
ROC-AUC values with six 100K mixed-in datasets from LSD. Results in red highlight unsuccessful classifications based on the commonly accepted criterion of ROC-AUC < 0.7 [Sindt2025]. Corresponding ROC curves are shown in Figure S1.

Benchmark calculations on a local machine (2 NVIDIA RTX 4500 ADA GPUs, 20 CPU cores) show that Boltz-2 affinity predictions can be collected at a rate of 92 sec/lig per GPU for a throughput of ca. 1,000 ligands per day. Although impressive relative to rigorous binding free energy calculations, this implies that library screening by Boltz-2 would be limited to below 10k compounds per week per GPU (Table 3). Similar calculations based on GPU-accelerated docking (UniDock, fast) or ML-based docking (KarmaDock) reveal speed-up factors of 2,000- to 4,000-fold relative to Boltz-2, opening to 10M-compound rankings per week. Strikingly, LigUnity achieved 33,000-fold scaling over Boltz-2, opening to 100M compound ranking in a few days of calculations (Table 3). Consequently, cofolding methods like Boltz-2 are three to four orders of magnitude slower than latest-generation docking and remain impractical for ultra-large library screening.

**Table 3.** Speed comparison between scoring methods. Screening rates are given in sec/lig. Speed-up factors refer to Boltz-2. Performances are given as screening time per dataset with the dataset size ranging from 1k to 1B compounds. Screening times expressed in the number of days, hours, minutes, and seconds are color-coded in grey, light blue, green and violet, respectively. When the screening time exceeded 15 days, it was considered as “no-go” and was color-coded in red. The benchmark shows that typical throughputs for co-folding (Boltz-2), physics-based docking (Vina), GPU-accelerated docking (UniDock), ML-based docking (KarmaDock) and foundational models (LigUnity) are 10k, 100k, 10M, 10M, and 100M compounds, respectively. All benchmark calculations were run on a local machine with 20 cores/RTX 4500 ADA.

| **oracle** | **setting** | **speed [sec/lig]** | **speed-up** | **№ compounds** |  |  |  |  |  |  | **Legend** |
|  |  |  |  | 1E+09 | 1E+08 | 1E+07 | 1E+06 | 1E+05 | 1E+04 | 1E+03 | no-go |
|---|---|---|---|---|---|---|---|---|---|---|---|
| **Boltz-2** |  | 92 | 1 | 1064815 | 106481 | 10648 | 1065 | 106 | 11 | 1 | days |
| **Boltzina** |  | 26,584 | 3 | 307685 | 30769 | 3077 | 308 | 31 | 3 | 7 | hours |
| **BoltzDock** | C=5/P=5 | 24,994 | 4 | 289282 | 28928 | 2893 | 289 | 29 | 3 | 7 | minutes |
|  | C=5/P=1 | 5,874 | 16 | 67986 | 6799 | 680 | 68 | 7 | 16 | 2 | seconds |
|  | C=1/P=1 | 2,418 | 38 | 27986 | 2799 | 280 | 28 | 3 | 7 | 40 |  |
| **Vina** | 20 cores | 1,696 | 54 | 19630 | 1963 | 196 | 20 | 2 | 5 | 28 |  |
| **UniDock** | detailed | 0,114 | 807 | 1319 | 132 | 13 | 1 | 3 | 19 | 2 |  |
|  | balance | 0,092 | 1000 | 1065 | 106 | 11 | 26 | 3 | 15 | 92 |  |
|  | fast | 0,034 | 2706 | 394 | 39 | 4 | 9 | 57 | 6 | 34 |  |
| **KarmaDock** | full | 0,02783 | 3306 | 322 | 32 | 3 | 8 | 46 | 5 | 28 |  |
|  | screening | 0,0236 | 3898 | 273 | 27 | 3 | 7 | 39 | 4 | 24 |  |
| **LigUnity** | full | 0,013082 | 7033 | 151 | 15 | 2 | 4 | 22 | 2 | 13 |  |
|  | screening | 0,002782 | 33070 | 32 | 3 | 8 | 46 | 5 | 28 | 3 |  |

The results collected on 100k datasets demonstrate that co-folding methods like Boltz-2 open to unprecedentedly accurate screening with stronger early enrichment. However, they also show that these methods are computationally expensive and unlikely to replace docking for ultra-large library screening. In the following, we explore how to introduce speed-up factors in the Boltz-2 family of methods to scale ultra large, while retaining an accuracy edge over standard docking or machine learning.

### Boltz-2 vs BoltzDock

To increase the screening throughput, the Boltz-2 affinity head was coupled to a docking engine. Inspired by the work of Furui and Ohue on Boltzina (Boltz-2+Vina) [Furui2025], we coupled Boltz-2 with UniDock to bypass the slow co-folding step and developed BoltzDock. This approach takes advantage of the GPU acceleration of UniDock, i.e. ca. 15x faster than Vina, while preserving the accuracy of physics-based docking. The BoltzDock performances were compared to Boltzina, Boltz-2 and UniDock. First, benchmark calculations on model datasets demonstrate that BoltzDock is 4x to 38x faster than Boltz-2 depending on the number of recycling steps (C) and docking poses (P); see Table 3. Second, the BoltzDock classification performances were assessed on six 100k mixed-in datasets from LSD. The results in Figure 3 show that Boltzina and BoltzDock underperform relative to Boltz-2, yielding ROC-AUC values lower by >0.1 units and are essentially on-par with docking. To improve the quality of the BoltzDock predictions, a straightforward consensus strategy that mixes the score of the top-ranked docking pose with the Boltz-2 affinity predicted for that pose was introduced; see *Methods*. The results in Figure 3 show that consensus scoring provides improved classifications on 100k datasets with a ROC-AUC increase of 0.046 units relative to Boltzina and 0.055 units relative to BoltzDock. Moreover, enrichment factor (EF) calculations show that BoltzDock with consensus (BoltzDock Cons) is on-par with Boltz-2, while being 38-fold faster; see Figure 2A and Table S2. Since consensus scoring combines precomputed docking scores with the Boltz-2 score of a single pose (see *Methods*), such improvement comes at no extra cost.

**Figure 3.**
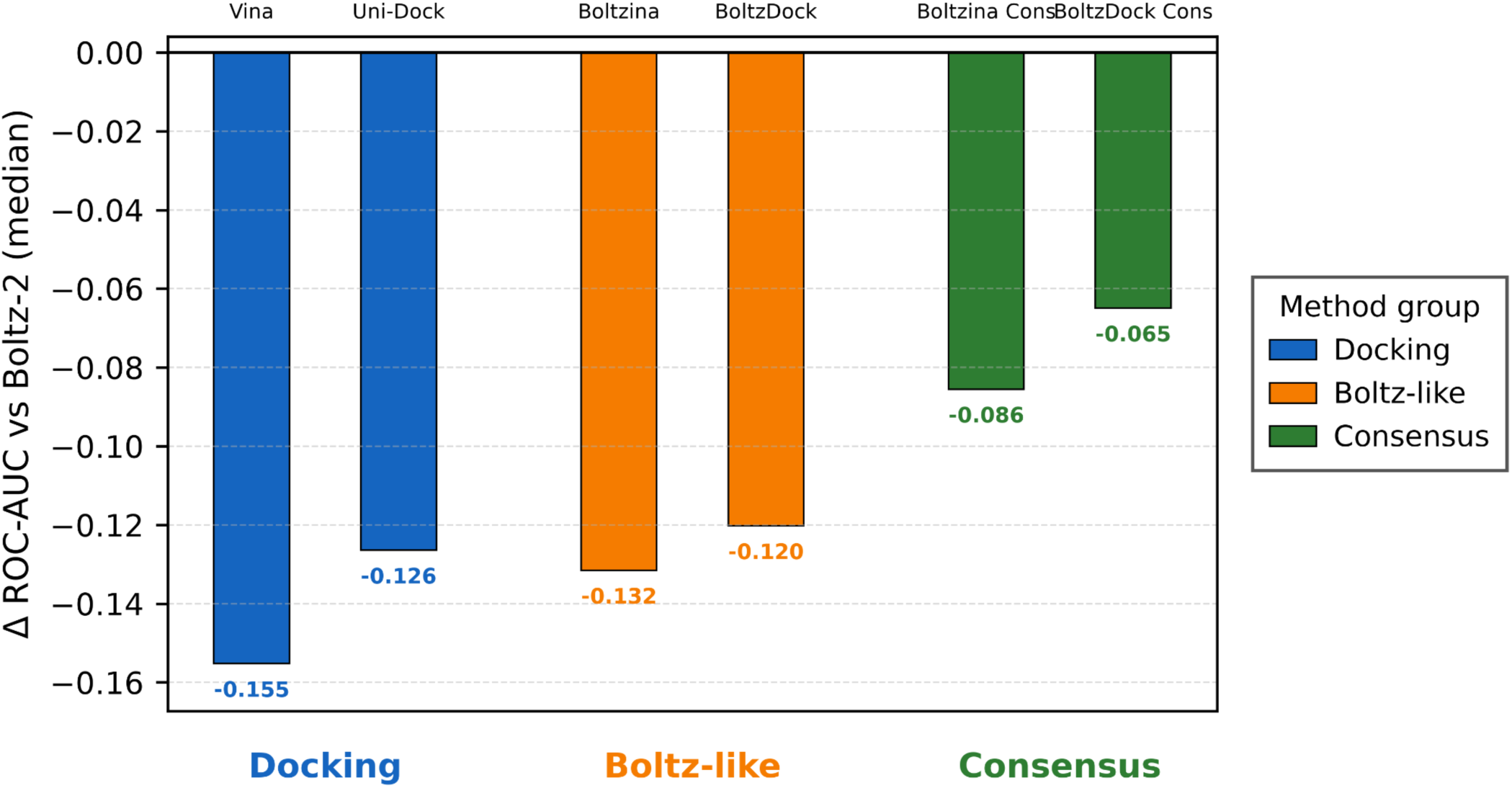
ROC-AUC of different scoring methods relative to Boltz-2. Results are presented on 100k mixed-in datasets from LSD. Bars represent the difference from Boltz-2 of the across-target median ROC-AUC. The results show that conventional docking is furthest behind Boltz-2 (Vina −0.155, Uni-Dock −0.126). Rescoring docking poses by Boltz-2 slightly improves (Boltzina −0.132, BoltzDock −0.120), while consensus scoring reduces the gap with Boltz-2.

Third, the performances of the most efficient version of BoltzDock with consensus (i.e. C1/P1) were tested using 10-fold larger datasets (1M compounds) with mixed-in actives. These virtual screening campaigns took 7-12 h on the ROMEO GPU cluster using twelve compute nodes with 4GPUs in parallel. The results in Table 4 show that BoltzDock with consensus provided successful classifications for all targets with a median ROC-AUC increased by 0.05 units relative to docking. More importantly, EF calculations at these datasets confirmed that BoltzDock Cons is 3-fold better enriching than docking at top 1% (Figure 2B), albeit performances can be target dependent; see Table S3.

**Table 4.** ROC-AUC values for six LSD targets with 1M mixed-in datasets. Δ values correspond to differences in ROC-AUC between BoltzDock and BoltzDock consensus with docking. Results in red highlight unsuccessful classifications based on the commonly accepted criterion of ROC-AUC < 0.7 [Sindt2025]. The corresponding ROC curves are shown in Figure S2.

|  | **Uni-Dock** | **BoltzDock** | **Δ<br>(BoltzDock - docking)** | **BoltzDock Cons** | **Δ<br>(BoltzDock Cons - docking)** |
|---|---|---|---|---|---|
| **ADRA2B** | 0,90 | 0,87 | -0,03 | 0,93 | 0,03 |
| **CNR1** | 0,90 | 0,80 | -0,10 | 0,93 | 0,03 |
| **DRD4** | 0,66 | 0,70 | 0,04 | 0,72 | 0,06 |
| **MTR1A** | 0,80 | 0,65 | -0,15 | 0,74 | -0,06 |
| **SC6A4** | 0,73 | 0,87 | 0,14 | 0,90 | 0,17 |
| **SGMR2** | 0,66 | 0,84 | 0,18 | 0,86 | 0,20 |
| **median** | **0,77** | **0,82** | **0,00** | **0,88** | **0,05** |

Together these results demonstrate that BoltzDock with consensus provides affinity predictions of higher quality than conventional docking, while being approximately 40-fold more efficient than Boltz-2.

### BoltzDock vs Machine Learning

To increase the throughput even further, we coupled BoltzDock with machine learning using a deep multi-layer perceptron; see *Methods*. Surrogate models for BoltzDock with consensus scoring were trained using progressively increasing budgets and their performances evaluated by comparing with direct BoltzDock scoring at 1M-mixed-in datasets. The results in Figure 4 show that albeit surrogate models underperform at small training budgets, their classification performances increase with the training-set size, approaching or even surpassing the original oracle ROC-AUC. By computing the ratio between the dataset size (1M) and the minimum training budget, the speedup introduced by machine learning could be quantified; see *Methods*. The results in Table 5 show that acceleration factors by machine learning are significant, they are strongly target/dataset dependent, and range from 7 to 3344 with a median value of 584. Thus, coupling BoltzDock with machine learning for screening 1M compounds improves the efficiency of the calculations by two to three orders of magnitude, except for the hardest datasets. We note that the estimated acceleration depends on the convergence criterion, i.e. the fraction of the oracle ROC-AUC used as target. For CNR1, the minimum training budget rose from approximately 1,000 compounds at 90% ROC-AUC, to 20,000 at 95% and 150,000 at 98%, i.e. compare **Figure 4** with **Figure S3** and **Figure S4**. **Figure S5** and **Figure S6** show how training budgets and acceleration factors vary with library size at the two lower thresholds.

**Figure 4.**
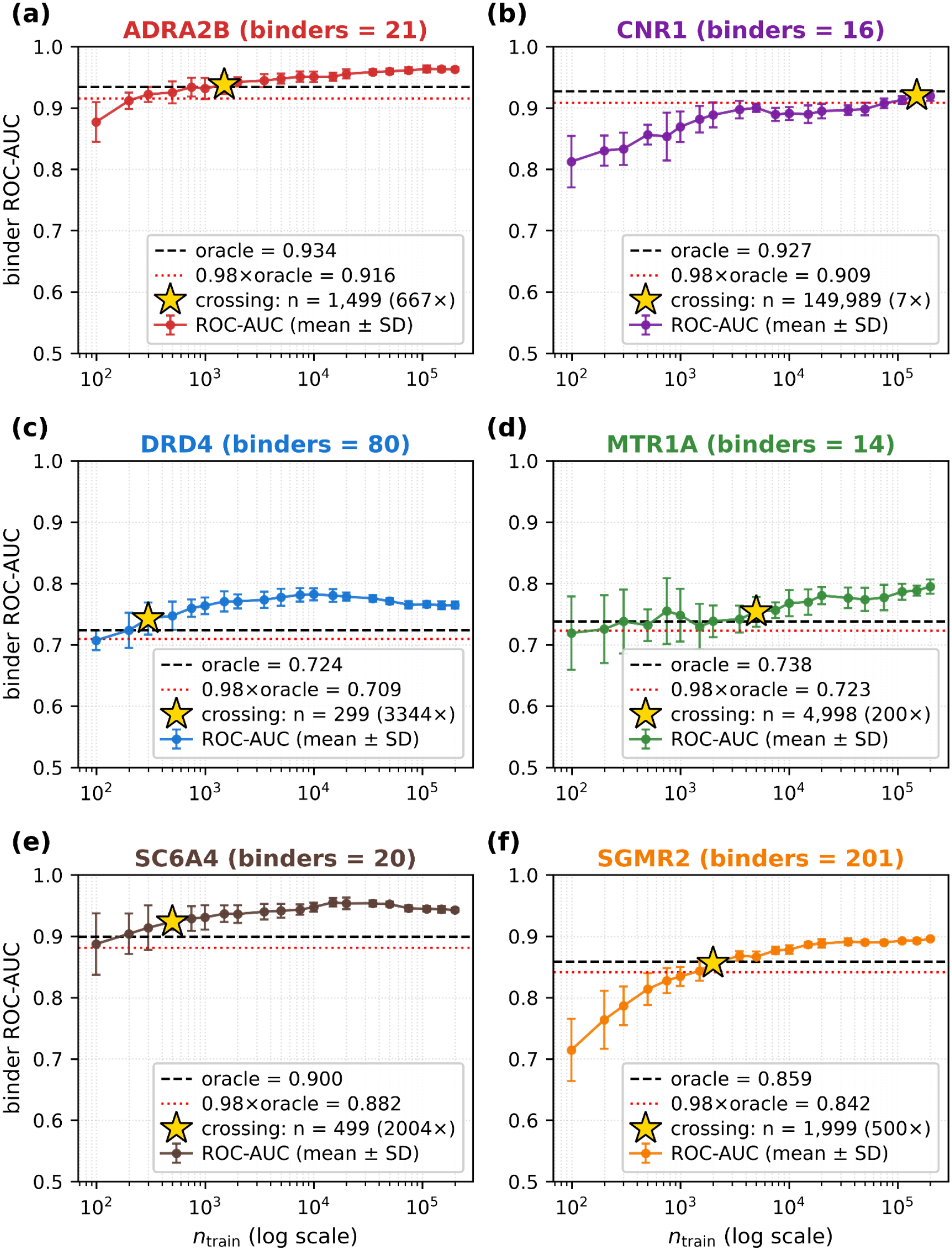
Minimum training budget analysis. Results are shown for six 1M mixed-in datasets from LSD. The name of the target and the number of true binders is given. For each dataset, the surrogate model ROC-AUC is shown as a function of the training budget. Datapoints correspond to mean ROC-AUC values over 10 independent runs. Error bars are ±1 SD. The black dashed line corresponds to the original oracle ROC-AUC (BoltzDock with consensus). The red dotted line shows the target ROC-AUC, i.e. 98% of the oracle ROC-AUC. The gold star marks the minimum training budget per dataset; i.e. the budget at which the lower whisker (mean − SD) of the surrogate ROC-AUC is above the target ROC-AUC; the corresponding acceleration is given in parentheses.

**Table 5.** Machine-learning accelerations at 1M datasets. For the determination of the minimum training budget, see Figure 4. For the definition of the acceleration factor, see *Methods*.

|  | **ADRA2B** | **CNR1** | **DRD4** | **MRT1A** | **SC6A4** | **SGMR2** | **median** |
|---|---|---|---|---|---|---|---|
| **Minimum training budget** | 1499 | 149989 | 299 | 4998 | 499 | 1999 | 1749 |
| **Acceleration factor** | 667 | 7 | 3344 | 200 | 2004 | 500 | 584 |

To explore how the speedup by machine learning varies with dataset size, the same analysis was repeated using progressively smaller datasets; i.e. 500k, 200k, 100k, 50k, 20k, and 10k compounds. For each target and library size, all known active compounds were added to a randomly sampled background. Ten independent cluster-stratified training sets were then acquired at each budget. The results in Figure 5 show that the minimum training budget is essentially independent of the dataset size, although it varies substantially from one dataset to another. In addition, they reveal that the acceleration by ML is proportional to the dataset size for all LSD targets, i.e. the larger the dataset, the stronger the acceleration. Interestingly, these findings highlight the existence of “scaling laws” for compound scoring by ML models that have intriguing implications for virtual screening. First, they highlight that some datasets like DRD4 and SC6A4, which require < 500 oracle predictions for training high-quality surrogate models, are relatively “easy” to handle and comparably easier than other datasets like CNR1, which require >100K datapoints. Second, they suggest that the complexity embedded in these datasets is finite and only weakly coupled with dataset size. Therefore, a finite number of oracle scores (i.e. the minimum training budget) appears to be sufficient to harness it in full and more spectacular accelerations are expected at larger dataset sizes (e.g. billion compounds), as we shall see. Taken together, these results demonstrate that one-shot surrogate models provide BoltzDock quality classifications at a minute fraction of the cost. Moreover, they show that by coupling BoltzDock with machine learning, the screening efficiency grows linear with the dataset size, thus opening to ultra-large chemical spaces.

**Figure 5.**
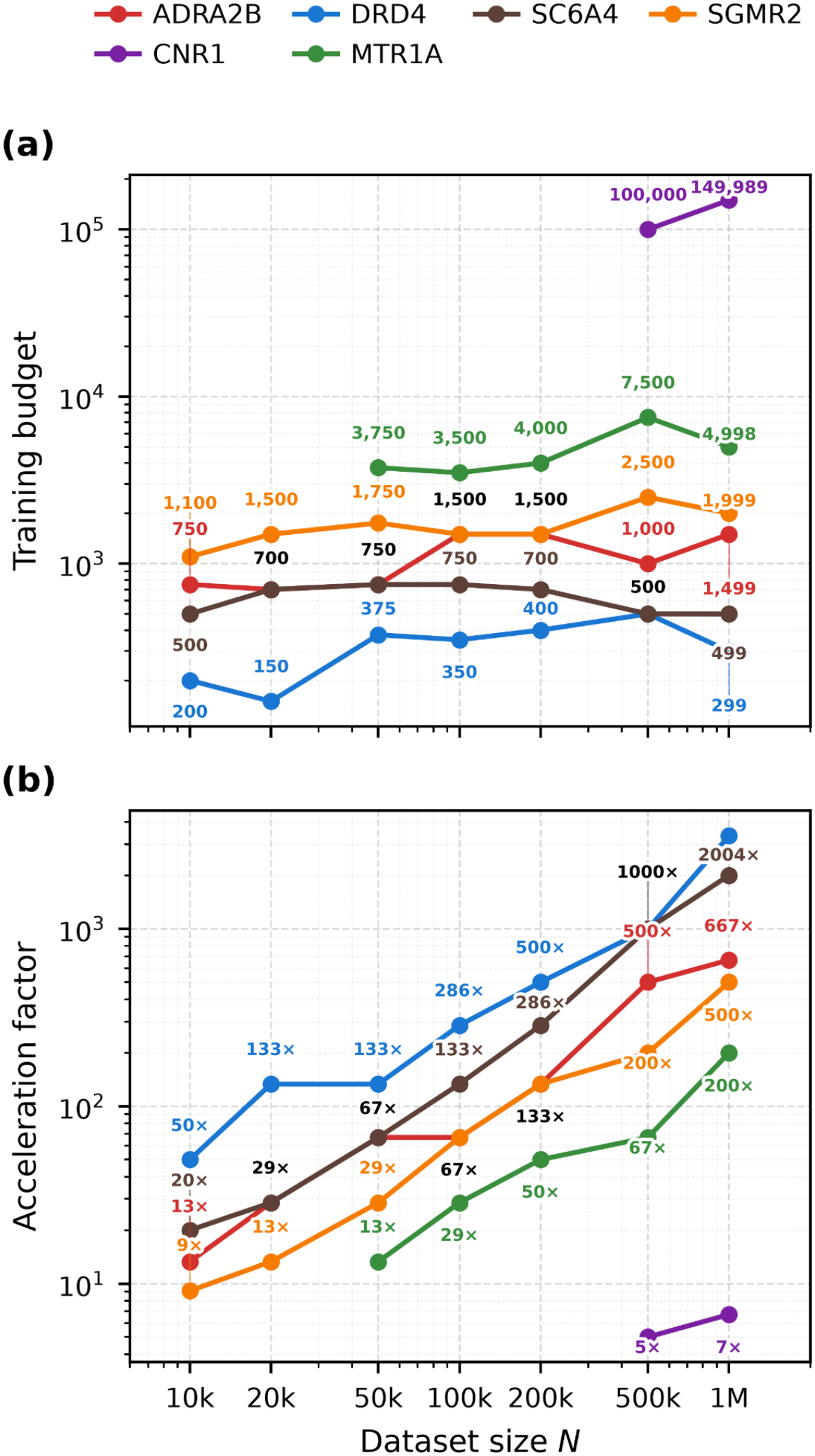
Scaling laws for compound scoring by machine-learning models. The results are shown for six LSD targets with 1M mixed-in datasets. On top, the minimum training budget is shown as a function of the library size. This budget corresponds to the number of direct BoltzDock evaluations for training a surrogate model to reach acceptable accuracy (98% of the original oracle ROC-AUC). On bottom, the corresponding accelerations obtained by the surrogate model predictions are given; see *Methods*.

For the sake of generality, the observed linear scaling behaviour was challenged in the hardest dataset, i.e. CNR1. For this purpose, the training set was increased 10-fold, 10M BoltzDock predictions were collected and the training budget examined using progressively larger datasets from 10k to 10M. The results show that for datasets of 1M compounds or more, the minimum training budget converges between 100,000 and 200,000 and the ML acceleration grows linear with dataset size; see Figure S7. We conclude that even challenging datasets like CNR1 can be harnessed by ML models, they only require a larger number of datapoints for training.

### Rescoring with BoltzDock

Achieving high ROC-AUC values with million- or multi-million-compound datasets does not guarantee per se preservation of early enrichment, which is essential in virtual screening. To test for it, we compared enrichment-factor profiles by surrogate models trained independently at the budgets selected in Table 5 with those obtained by BoltzDock consensus (the original oracle) and UniDock (docking) across different ranking cutoffs (Figure 6, thick lines). The results show that surrogate-model enrichment at top 1% was generally higher than docking, i.e. 2.5-fold and 4.5-fold in ADRA2B or SGMR2, and 1.6-fold overall (Table S4). At the same time, in all but one dataset (SC6A4), the surrogate-model enrichment was lower than BoltzDock, which was 1.6-fold more enriching overall (Table S4). Thus, it appears that surrogate-model predictions albeit being orders of magnitude faster than BoltzDock and more accurate than docking, do not reach the original oracle quality and might benefit from rescoring. To test the hypothesis, we rescored the top 0.1%, 0.5%, 1%, 5%, and 10% of the ranking by replacing the surrogate-model predictions with available BoltzDock scores and recomputed the enrichment factor profiles for all datasets (Figure 6, thin lines). BoltzDock rescoring improves compound enrichment at top 1% and 0.1% in most cases, thus “filling” the gap between the surrogate-model and original oracle predictions; see DRD4 and SGMR2 for illustration. Therefore, rescoring of the top fraction of the virtual screening hit list by direct BoltzDock scoring appears to be beneficial and is recommended.

**Figure 6.**
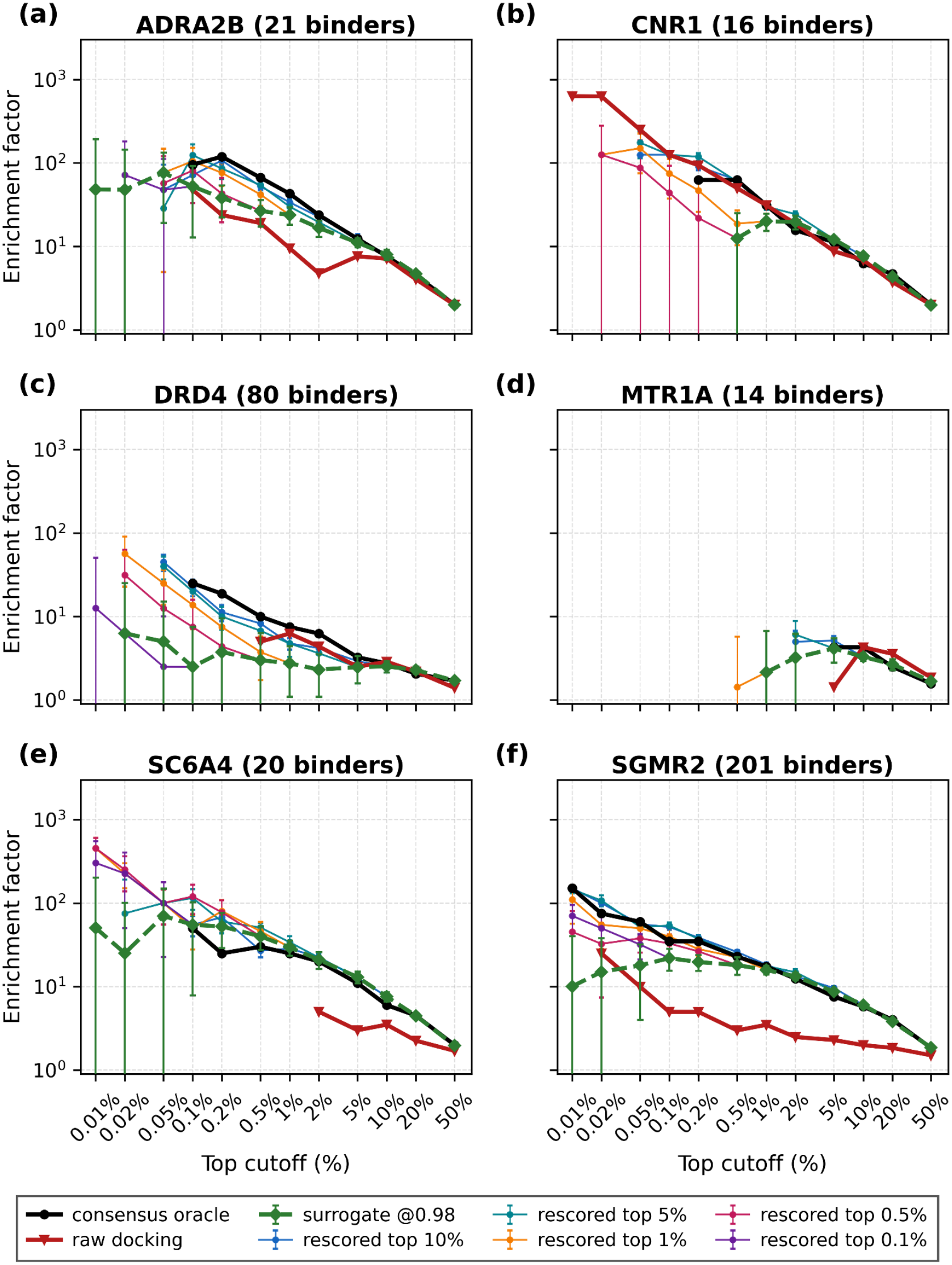
Compound enrichment at the top fractions of the hit list. Enrichment factors at different fractions (top-% cutoff) are shown for 1M mixed-in datasets. Thick lines correspond to BoltzDock-consensus (black), UniDock (dark red), and BoltzDock ML-surrogate (green). Error bars on the ML results correspond to the standard deviation over ten replica calculations. Thin lines show results after BoltzDock rescoring of the top 0.1, 0.5, 1, 5, and 10% of the initial surrogate-model ranking. Datapoints were omitted when the corresponding top fraction contained no true binders.

### Ultra-large Virtual Screening

To demonstrate the relevance of Boltz-like scoring for ultra-large library screening, we selected AmpC β-lactamase as an additional target from LSD [Hall 2025]. The complete AmpC library from lsd.docking.org contained approximately 1.47 billion molecules, including 286 experimentally characterized reference compounds used in the pseudo-prospective study. The retrospective 1M and 10M datasets included 291 known inhibitors each. Since AmpC was not part of the datasets used for the development of BoltzDock and prior mixed-in studies [Cecchini2026], it provides an independent billion-scale test for the pipeline.

First, we probed the BoltzDock classification performance at one-million (1M) and ten-million (10M) compound datasets sampled randomly from the AmpC library and supplemented with the known active compounds (i.e., mixed-in). On the 1M dataset, the ROC-AUC increased from 0.728 by UniDock to 0.928 and 0.908 by BoltzDock with and without consensus, respectively (Figure 7). The improvement was particularly pronounced at the top of the ranking. At 1% cutoff, UniDock recovered only 4 of the 291 known active compounds corresponding to an enrichment factor of 1.37, whereas BoltzDock with consensus recovered 101 active compounds, achieving 34.71 enrichment, which is ca. 25-fold higher than docking at this cutoff (Table S5). On the 10M dataset, UniDock, BoltzDock, and BoltzDock with consensus produced ROC-AUC values of 0.749, 0.875, and 0.907, respectively (Figure 7). At the top 1%, UniDock recovered 8 active compounds for an enrichment of 2.75, whereas BoltzDock with consensus recovered 92 active compounds for an EF of 31.62, providing a relative enrichment 11-fold higher than docking (Table S5). The sustained relative enrichment at both 1M and 10M datasets illustrate that the advantage of using Boltz-like quality scoring vs docking does not vanish as the library grows.

**Figure 7.**
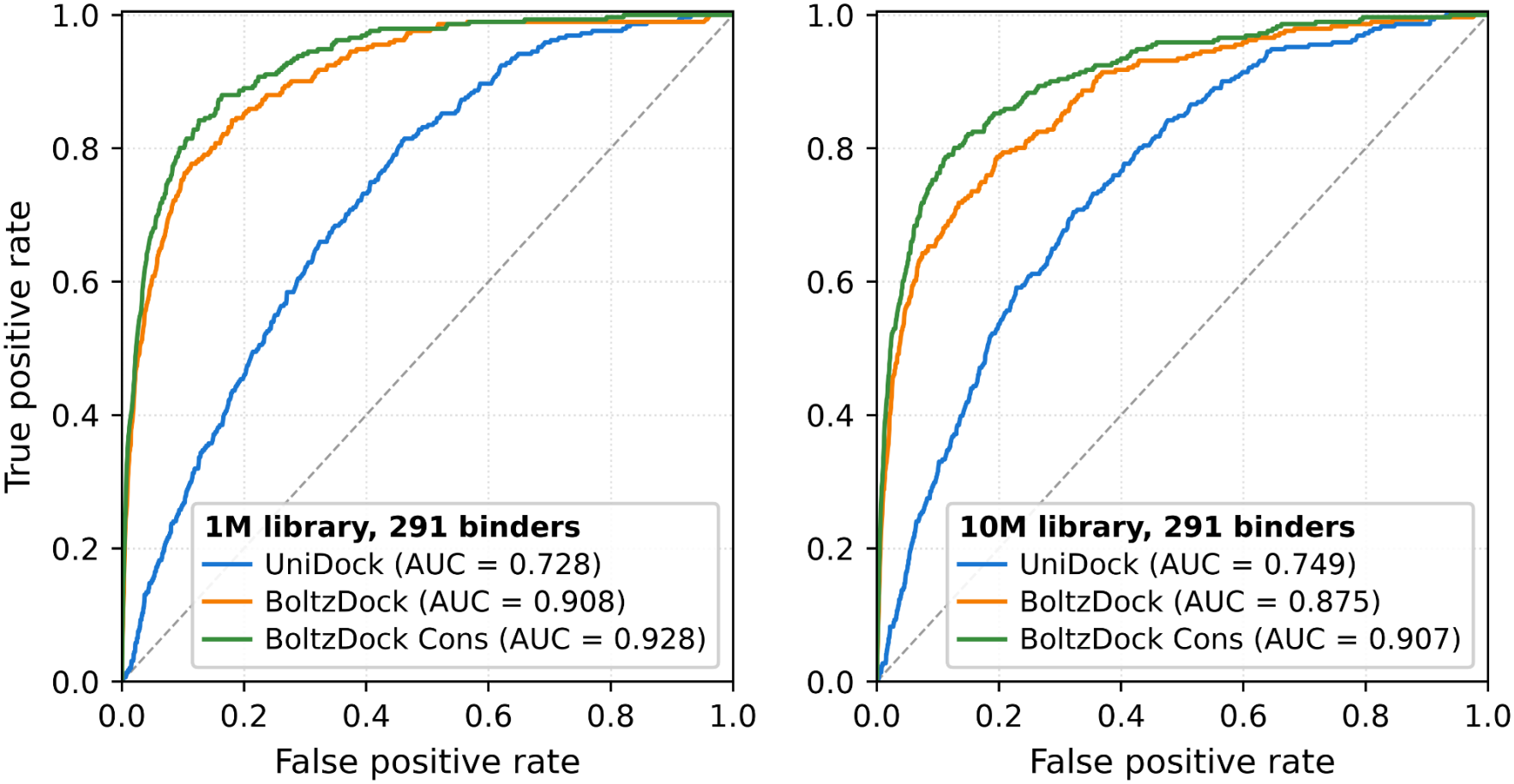
ROC analysis for AmpC. ROC curves comparing the classification performances of UniDock, BoltzDock and BoltzDock with consensus at 1M (left) and 10M (right) LSD mixed-in datasets are shown. For the purpose of the analysis, the 291 compounds with experimental Ki values measured *in vitro* were labeled as positives, whereas all remaining compounds were treated as negatives. The dashed line illustrates random classification performances.

Next, we trained a surrogate model of BoltzDock consensus for scaling ultra large. First, we examined the number of explicit BoltzDock evaluations required for training a one-shot surrogate till convergence. The minimum training budget and corresponding acceleration were determined using the same stringent criteria used for the six-target LSD dataset; i.e. 98% of the BoltzDock ROC-AUC. The results in Figure 8 show that the AmpC dataset was comparatively “easy” to learn. Approximately 500 explicitly scored molecules were sufficient to reach satisfactory accuracy with 1M compounds, while less than 1,000 were needed with 10M compounds. Therefore, although the size of the library increased by one order of magnitude, the training budget for high-quality scoring increased only two-fold, consistent with the favourable scaling behaviour observed across the six-target panel (Figure 5). Interestingly, these training budgets correspond to acceleration factors of 3-4 orders of magnitude relative to direct oracle scoring.

**Figure 8.**
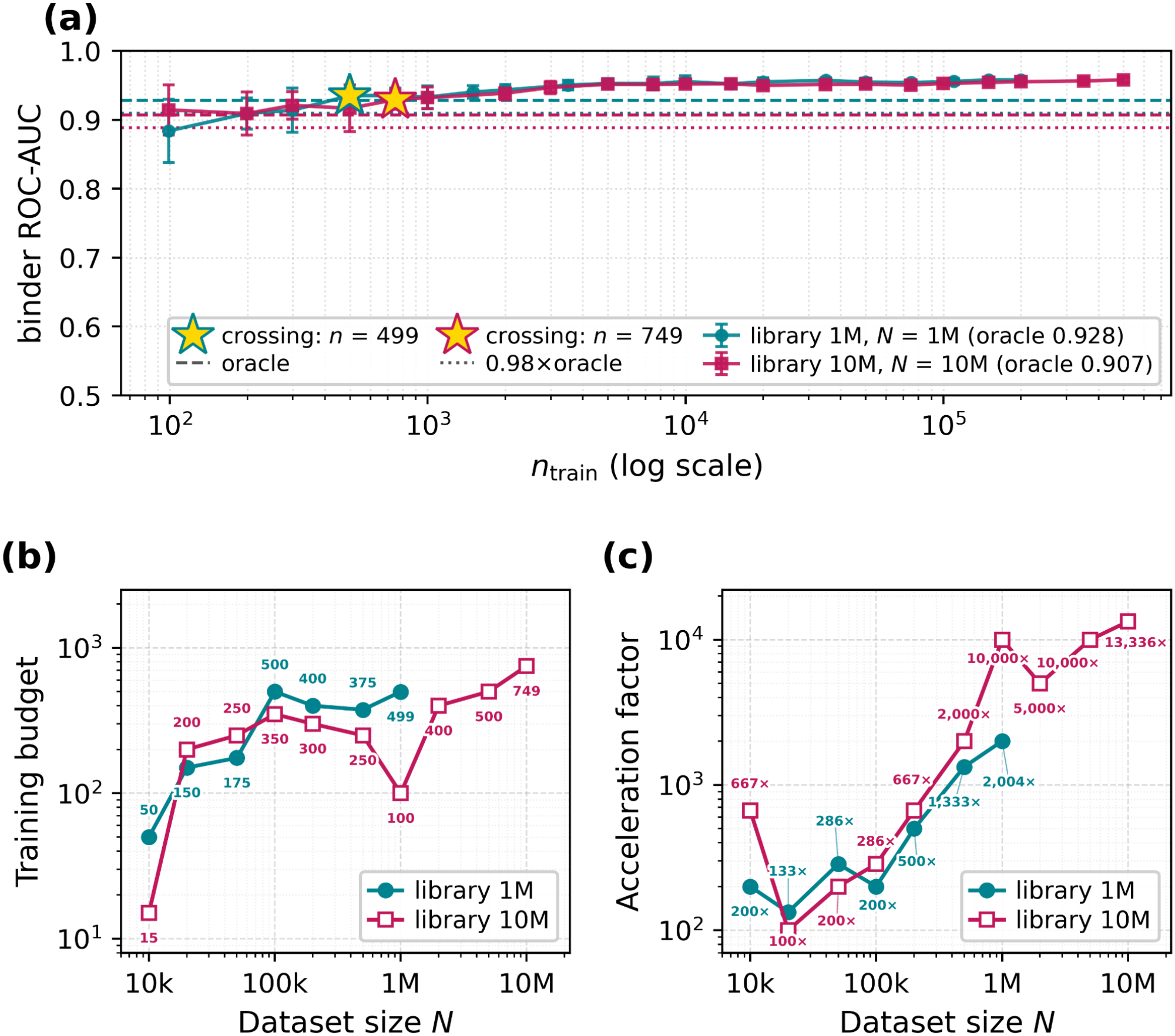
AmpC retrospective analysis. Binder ROC-AUC, training budget and corresponding acceleration were analyzed with 1M and 10M mixed-in datasets. Filled circles and open squares refer to sub-pools of 1M and 10M datasets, respectively. (a) The surrogate-model binder ROC-AUC is shown as a function of training-set size. Dashed lines show ROC-AUCs by direct BoltzDock scoring, whereas dotted lines show 98% of it (i.e. our convergence criterion). Stars highlight the minimum training budget for the entire datasets. Datapoints are averages over ten replica calculations (training+testing), while error bars correspond to ± 1 SD. (b) The minimum training budget and (c) corresponding acceleration by machine learning are shown as a function of dataset size. Sub-pools contain all 291 binders and a random draw of non-binders.

Then, we analyzed the enrichment provided by BoltzDock-surrogate scoring at the top fractions of the hit list; see Figure 9. The data collected indicate that one-shot ML models trained with stringent criteria largely reproduce the enrichment profile by the original BoltzDock scoring and are substantially more enriching than UniDock, particularly near the top of the ranking; i.e. 21-fold and 11-fold stronger enriching than conventional docking at top 1% with 1M and 10M datasets, respectively (Table S5). Thus, the accelerations of three to four orders of magnitude by machine learning with 1M or 10M datasets, respectively, are achieved without compromising the ability of the model to provide strong early enrichments, even after a ten-fold increase in library size.

**Figure 9.**
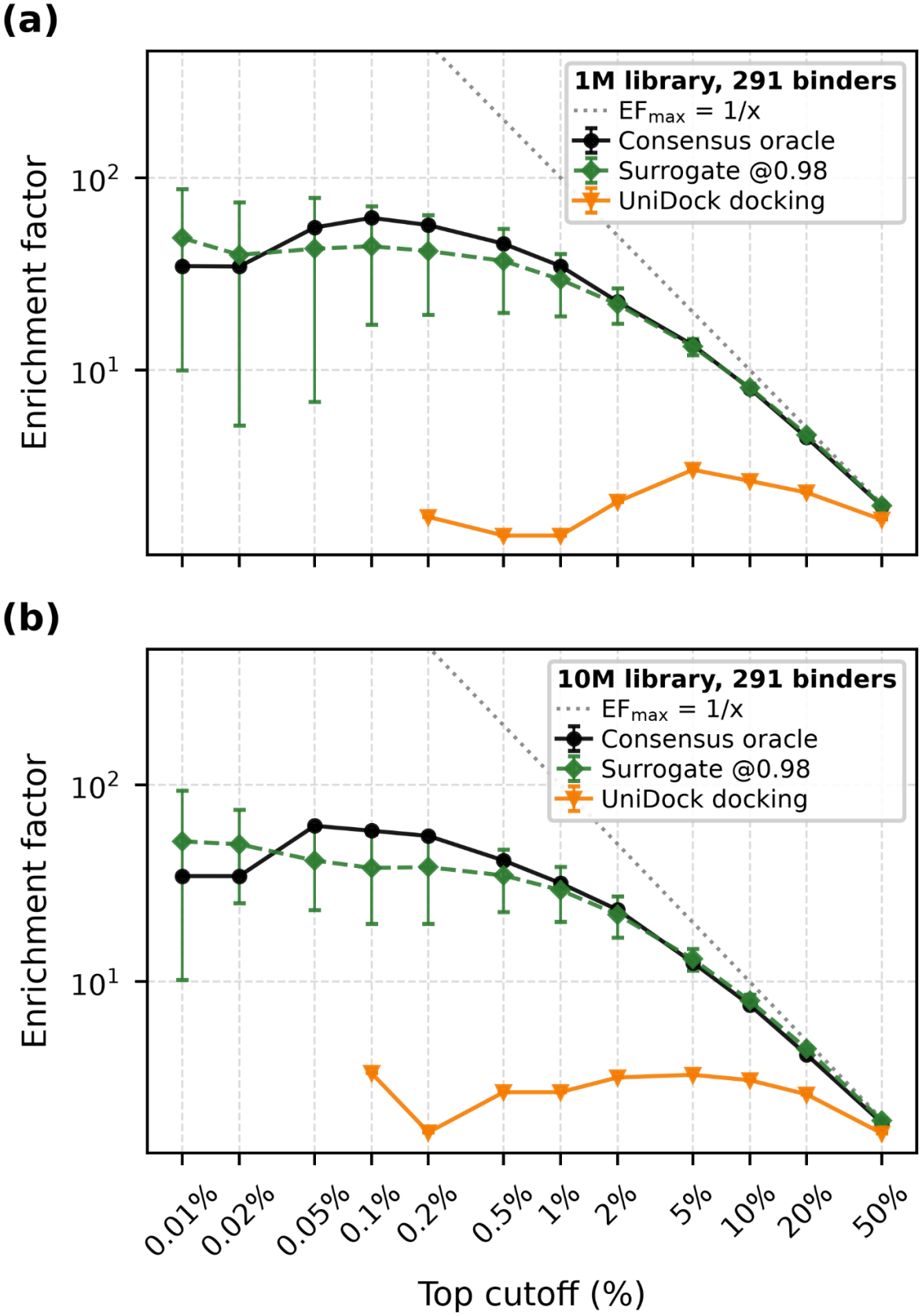
Enrichment factor profiles from the screening of 1M and 10M AmpC mixed-in datasets. Enrichment achieved by the consensus oracle, the BetterNN surrogate and raw docking on AmpC, as a function of the top-ranked fraction of the library screened. (a) 1M library, (b) 10M library; both contain the same 291 compounds with a measured in-vitro Ki. The surrogate is the one-shot model trained on 499 molecules for the 1M library and 998 for the 10M library; points are means over 10 seeds and error bars ±1 SD. The oracle and docking rankings are deterministic and therefore carry no error bar. The dotted line shows 1/x for reference, where x is the fraction of the library screened. Points at which no binder is recovered (EF = 0) cannot be drawn on a logarithmic axis and are omitted. Per-cutoff values, including the number of binders recovered, are listed in Table S5.

With uniform random sampling and all known inhibitors excluded from training, the surrogate recovered an average of 73 and 87 of the 291 known inhibitors in the top 1% of the 1M and 10M libraries, respectively (Table S6), compared with 4 and 8 for UniDock (Table S5). Last, the entire AmpC library (1,468,863,695 molecules) was screened semi-prospectively. For this purpose, the abovementioned 10M dataset with binding affinities predicted by BoltzDock with consensus was used for training. All experimentally active compounds were excluded from the training set and retained exclusively for subsequent retrospective analyses. Surrogate models based on a one-shot acquisition were trained using budgets from 100 to 1M molecules and used for scoring the rest of the library. The performances of these models were evaluated by comparing ROC-AUC values and enrichment factors for the 286 true binders of the library. The ROC results show that starting from 10,000-compound training, the value of the ROC-AUC stabilizes around 0.94, reaching a maximum value of 0.95 at 1M training (Figure S8). Consistently, enrichment factors at the top 0.1% appear to be only weakly coupled to the training budget (Figure S9), confirming that 10,000 BoltzDock evaluations are sufficient for training at the billion scale; this corresponds to an acceleration of ca. 100,000-fold relative to direct oracle screening. Most importantly, when the performance of the BoltzDock surrogates were compared to those of equivalent models trained on UniDock scores (Figure 10), we found that Boltz-Dock scoring was substantially more enriching than docking (ca. 8-fold at top 1%) even at the billion scale. Nonetheless, the actual number of experimentally active compounds recovered in the very top fractions remains rather low: 99.4 ± 13.0 in the top 1% (15M); 14.0 ± 5.1 in the top 0.1% (1.5M); and 1.6 ± 0.8 in the top 0.01% (150k) based on 10k-compound training (Table S7); the number of compounds corresponding to the different fractions of the library is given in parentheses. Given the almost ideal performances of the BoltzDock surrogate relative to the original oracle with 1M and 10M datasets (Figure 9), BoltzDock rescoring was deemed unnecessary.

**Figure 10.**
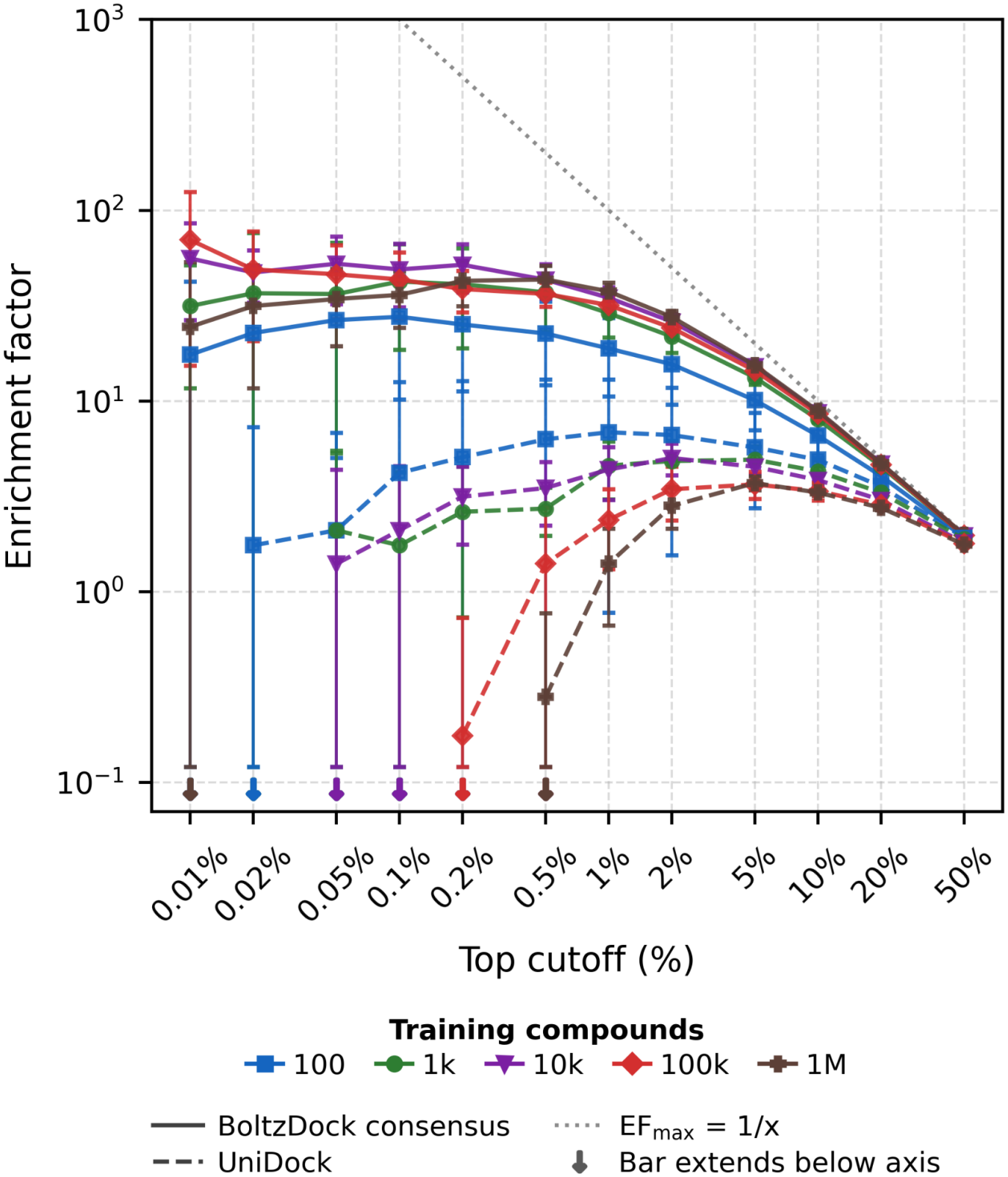
Enrichment factors at different fractions of the hit list by surrogate-model screening (AmpC 1,47B). Solid and dashed lines correspond to surrogate models trained on BoltzDock and UniDock scores, respectively. Five training budgets were considered from 100 to 1M compounds. Error bars indicate ±1 SD over ten draws. Curves were stopped where the model stops retrieving true binders (e.g. docking at top 0.01% with 100-compound training). The dotted line shows the theoretical ceiling, EF_max = 1/x. Per-cutoff values at 0.01%, 0.1%, 1% and 5% including the number of binders recovered are listed in Table S7 (BoltzDock, training budgets from 1,000 to 1M compounds) and Table S8 (UniDock, training budgets from 100 to 1M compounds).

On the cost of virtual screening, the generation of ten-million BoltzDock scores for surrogate-model training took approximately 111 hours on twelve compute nodes at the ROMEO cluster (each with 4 NVIDIA H100 GPUs, 32 CPU cores, 256 GB RAM). Featurization of the training set as bit-packed Morgan+AtomPair fingerprints and model training took, respectively, 8.7 min and 52 min on a local computer (1 NVIDIA RTX 3080 GPU, 12 CPU cores). Last, prioritization of the 1.47B-compound library by surrogate-model scoring took approximately 26 node-hours, which corresponds to 2.17 h wall-clock time since the calculation was distributed over twelve concurrent tasks each exploiting 16 CPU-cores and one H100 GPU; see Table 6. The results show that collecting BoltzDock scores for training a surrogate model is the bottleneck. However, for training budgets between 1k to 10k compounds, like those recommended by our retrospective analysis of several LSD datasets (Table 5), BoltzDock scoring would take 0.5 h to 5.5 h on a single H100 GPU card. Since library screening by ML (i.e. featurization plus inference) can be run at a speed of 6.39 10^-5^ sec/lig, the prioritization of 1B compounds takes approximately 17.5 h per GPU. This latter combined with the cost of collecting 1,000 to 10,000 BoltzDock scores for training yields a total screening time of 18h to 23h, i.e. less than one day. Therefore, the synergistic combination of BoltzDock scoring with one-shot machine learning provides billion-compound rankings with near Boltz-2 quality on a daily basis; note that this approach is ca. 1M-fold more efficient than exhaustive Boltz-2 scoring (Table 3); note also that these estimates do not take into account the cost of downstream rescoring by BoltzDock and/or more expensive methods.

**Table 6.** Measured costs of virtual screening by BoltzDock.

| **Stage** | **Scale** | **Hardware** | **Wall time** | **Rate [sec/lig]** | **Rate/GPU [sec/lig]** |
|---|---|---|---|---|---|
| BoltzDock oracle training set | **10M** compounds | 12 nodes<br>H100 GPU<br>4 GPU/node<br>32 cores/node | **111 h** | 0.0399 | 1.918 |
| Featurization (Morgan-2048 + AtomPair fingerprints, bit-packed) | **10M** compounds | 1 node<br>RTX 3080<br>1 GPU<br>8 cores | **8.7 min** | 5.22 10<sup>-5</sup> | 5.22 10<sup>-5</sup> |
| Surrogate-model training | **10M** compounds | 1 node<br>RTX 3080<br>1 GPU<br>8 cores | **52 min** | 3.12 10<sup>-4</sup> | 3.12 10<sup>-4</sup> |
| Library screening (Featurization + inference) | **1.47B** compounds | 12 tasks<br>H100 GPU<br>1 GPU/task<br>16 cores/task | **2.17 h** | 5.32 10<sup>-6</sup> | 6.39 10<sup>-5</sup> |

### Discrimination of experimentally tested AmpC inhibitors

To evaluate BoltzDock ranking among experimentally tested compounds, the entire set of compounds tested by Liu et al. [Liu2025] including those that were found to be experimentally inactive, was considered. After excluding problematic assays, compounds without valid scores, and training overlaps, the resulting hit list contained 1,425 compounds, including 291 inhibitors with Ki <400 µM. Of them, 41 compounds had Ki <40 µM, and 16 had Ki <10 µM. Existing BoltzDock surrogates trained on 100 to 1M direct scores were challenged without retraining. The results show that these models distinguish true inhibitors from non-hits across all training budgets (Table S9). With 10,000-compound training the ROC-AUC was 0.754, compared to 0.760 for the original DOCK scores, and compound discrimination was particularly strong at tighter potency thresholds with ROC-AUC of 0.880 for Ki <40 µM and 0.915 for Ki <10 µM, compared to 0.760 and 0.799 for DOCK, respectively. Increasing the training budget to 1M compounds yields only marginal improvement with ROC-AUC being 0.787, 0.903 and 0.943 for Ki <400 µM, <40 µM, and <10 µM, respectively. Within this panel, the models trained on 10,000 compounds recovered on average 8.5 of the 16 inhibitors with Kᵢ <10 µM within the top 100, compared with 4 for DOCK. We conclude that the ability of BoltzDock to distinguish active compounds from inactive ones at AmpC is on-par with DOCK overall, but it recovers approximately twice as many inhibitors with Kᵢ <10 µM as DOCK among the top 100 tested compounds.

### Objective characterization of datasets

The results in Figure 5 show that targets like DRD4 or SC6A4 require only a few hundreds of oracle evaluations to train a surrogate model able to reproduce the original oracle’s ranking ability. In sharp contrast, datasets like CNR1 require a sizable fraction of the library to be explicitly scored. To help the prospective characterization of chemical datasets, a binder-free approach based on the analysis of small library fractions or *probes* was explored. First, a 1M probe was extracted from the library and scored with a given oracle (e.g. BoltzDock). Molecules ranked in the top 0.01%, i.e. 100 compounds, were then labeled as pseudo-binders and a one-shot surrogate model was trained on a cluster-stratified sample of 0.1% of the probe (approximately 1,000 compounds) and evaluated on the entire probe. The ROC-AUC performance to classify the pseudo binders, here named probe ROC-AUC or pAUC, was used to estimate the complexity of the dataset, with high pAUC characterizing easy datasets and low pAUC the hard ones.

The results on the six LSD datasets indicate that CNR1 is the hardest of the pool (pAUC of 0.56), whereas DRD4 is the easiest (pAUC of 0.98); see Table S10. Interestingly, we found that pAUC based on 1M probes and 100 pseudo binders is linearly correlated with the log of minimum training budget in the six LSD datasets (Figure 11). By splitting the training budget into decade categories (i.e. 1k, 10k, 100k, etc.), the observed correlation provides the approximate number of oracle predictions required for ultra-large library screening based on probe analyses of 1M compounds (i.e. pAUC) (Table S11). Interestingly, this approach correctly predicts the order of magnitude of the training budget for AmpC to be around 1000 compounds with no experimental information provided. The results indicate that pAUC is not only useful to estimate the complexity of the dataset but also to anticipate the training budget for a given dataset prospectively, i.e. with no need of experimental binders.

**Figure 11.**
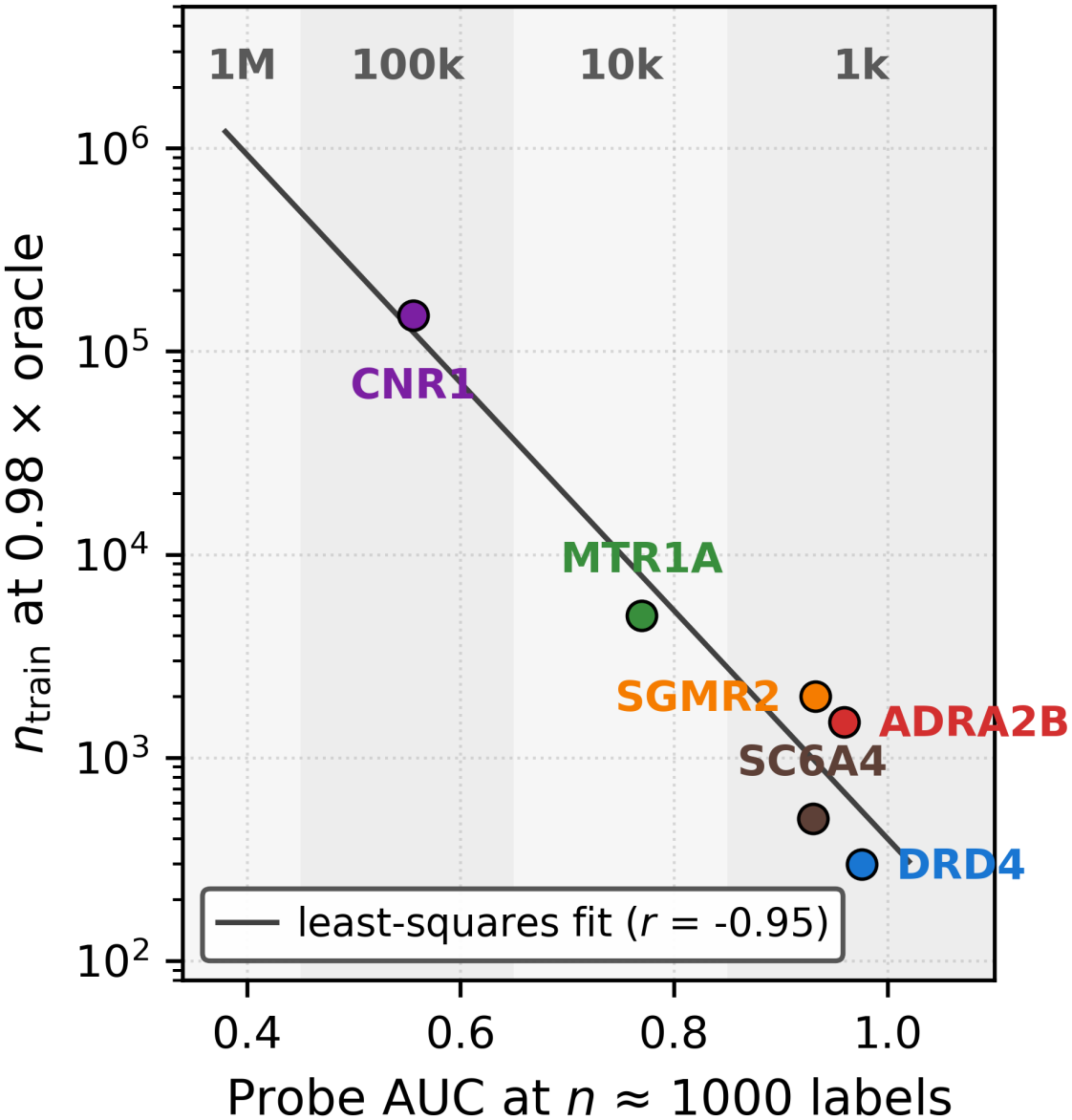
Correlation between probe ROC-AUC (pAUC) and minimum training budget at six 1M datasets from LSD. The results collected with 1M probes and 100 pseudo-binders and 1,000 training compounds show a linear correlation between pAUC and the log(training budget) to fulfill the 0.98-AUC criterion (see *Methods*) with a Pearson coefficient of -0.95.

## Discussion

Virtual screening of ultra-large chemical libraries by docking has opened to the identification of potent ligands with novel chemotypes [Gorgulla 2020; Sadybekov2022; Brezinova2026]. Here, we report on a strategy for prioritizing ultra-large chemical libraries that is both more accurate and more efficient than docking. Our method relies on the synergistic combination of GPU-accelerated docking by UniDock, binding affinity predictions by Boltz-2, and machine learning to scale ultra large. The approach yields active-compound enrichments at the top 1% of the ranking that are 3-fold higher than conventional docking, while granting billion-compound screenings on a daily basis. These performances are the result of several levels of innovation. First, the use of scoring functions typically used in docking is replaced with affinity predictions by Boltz-2, which were shown to provide more accurate ligand classifications [Cecchini2026; Bret2026]. Second, a minimum consensus strategy that combines Boltz-2 affinity predictions with docking scores is introduced to improve the robustness of ligand ranking, even at targets where Boltz-2 would be prone to fail. Third, molecular docking is combined with Boltz-2 scoring to by-pass the slow co-folding step, providing a speed-up of approximately 40-fold. Last, Boltz-family scoring is coupled with machine learning based on one-shot compound acquisitions to increase the throughput by 3-4 orders of magnitude and score ultra efficiently. This design opens to robust, billion-compound screenings with Boltz-family scoring per day on H100 GPU resources.

The retrospective analysis of six 1M-compound datasets extracted from the Large-Scale Docking (LSD) database highlights that the use of machine learning as a surrogate for BoltzDock, albeit being ultra efficient, does not reach the original oracle quality. BoltzDock rescoring of the surrogate-ranked top 1% improved enrichment in the top 0.1% for four of the six targets (Figure 6). Across the four targets with nonzero enrichment before rescoring, the mean fold change was 2.6. These results support the conclusion that rescoring the surrogate shortlist improves early recovery without scoring the entire library. Although the latter requires extra calculations, the refinement of the ranking is significant and on-reach even at the billion scale; we note that 10M BoltzDock calculations can be collected in less than one week on realistic compute resources, as shown for AmpC. Albeit appealing, rescoring with Boltz-2 would take approximately six months on the same resources. The availability of rapid, Boltz-like quality scoring as provided by BoltzDock, thus grants a competitive advantage over both docking and co-folding methods for ultra-large library screening.

The results reported on the six-plus-one LSD datasets show that surrogate-model training is achieved at a budget that is nearly invariant with dataset size, albeit the budget is strongly dataset dependent. These findings have intriguing consequences. First, once training is complete, scoring with a surrogate model provides speedups of several orders of magnitude compared to direct-oracle screening with acceleration factors that increase almost proportionally with library size; e.g. speedups of 1,000-fold and 10,000-fold were achieved with AmpC for libraries of 1 million and 10 million compounds, respectively. This approach, therefore, not only enables ranking of billions of compounds per day, as shown for AmpC, but it opens to the exploration of virtually unlimited chemical spaces. Note, however, that the larger the chemical space, the larger the number of compounds that would need to be rescored (e.g., 1% of 1T corresponds to 10B compounds). Second, the training budget required to converge on a high-quality surrogate model provides an original metric for an objective characterization of dataset complexity. The results collected in this work show that DRD4 and SC6A4 are “easy” to handle, as 500 BoltzDock scores are enough for training a surrogate model in full. By contrast, the CNR1 dataset is much “harder” and requires > 100,000 oracle predictions to be collected. Understanding the origin of dataset complexity and developing tools to characterize it prospectively is critical for drug discovery. In this work, we found that probe analyses, where a small fraction of the library is used to train a surrogate model and the ranking performances compared with direct oracle scoring, are useful to estimate dataset complexity prospectively and anticipate the required training budget for ultra-large library screening, even when no or little binders are known.

Our pseudo-prospective demonstration with the entire AmpC dataset (1.47B) extends the use of one-shot surrogate models with Boltz quality scoring to billion-compound libraries. For training, explicit BoltzDock calculations were restricted to small subsets up to 1M compounds, and the resulting surrogates used to rank the rest of the library. These models successfully enriched known inhibitors within the top 1% (ca. 100 of the 286 known actives with 10,000-compound training) and outperformed corresponding models trained on docking scores. However, the recovery of active compounds remained sparse at the narrowest evaluated cutoffs (ca. 15 in the top 0.1% and 2 in the top 0.01% for the same training budget), which are most relevant for experimental testing. The limited recovery does not, by itself, establish a low prospective hit rate. In the original docking campaign against AmpC, Liu et al. screened approximately 1.7 billion compounds and tested experimentally 1,521 selected molecules [Liu2025]. The inhibitors identified in this study likely represent a tiny, DOCK-prioritized sample of the library’s potential binders. A statistical model relating DOCK ranks to experimental binding affinities predicts approximately 500,000 inhibitors with Kᵢ <400 µM in the original AmpC library, with only 3% predicted to occupy the top 50,000 original DOCK ranks [Moesgaard2026]. In addition, Liu et al. showed that one weak inhibitor could be identified among 70 compounds extracted in regions near DOCK ranks 116M, 326M and 779M, confirming that active compounds can be found far below the top-ranking ones [Liu2025]. Thus, our retrospective analysis of the AmpC dataset measures recovery of the inhibitors discovered by Liu et al rather than recovery of the library’s entire binder population, and it does not exclude enrichment of different sets of binders. Interestingly, a retrospective analysis of the entire set of compounds experimentally tested by Liu et al (both active and inactive compounds) shows that BoltzDock scoring classifies the most potent inhibitors (Ki<10uM) significantly better than the original DOCK; i.e. ROC-AUC of 0.915 versus 0.799 for DOCK. Altogether, these findings strengthen the expectation that BoltzDock screening of ultra-large libraries will yield new and potent chemotypes. The prospective hit rate of our approach, however, remains to be established.

Further improvement in compound prioritization at the very top of the BoltzDock ranking (<1%) could come from different sources, such as refinement of compound scoring, its surrogate approximation, or receptor and ligand-pose preparation; e.g., the original AmpC campaign used a crystallographic receptor with alternative Q120 conformations, whereas our simpler workflow used a fixed co-folded receptor and UniDock-generated poses [Liu2025]. The present comparison does not isolate these contributions. In addition, our retrospective analysis of training budgets at six LSD targets yielded a median requirement of approximately 1,750 oracle predictions for machine learning. Therefore, the same approach could potentially be used in combination with more expensive affinity estimators such as RBFE or ABFE without loss of generality, although their training requirements would need to be established separately. Such extensions are not necessarily impractical: ML-guided AQFEP already provides a precedent for combining fast absolute free-energy calculations with surrogate model learning [Crivelli-Decker2024]. In addition, more efficient learning protocols such as active learning [Marin2024], and/or retrieval-based acquisition strategies that seek for nonredundant information across the chemical space like RAD [Hall2024], might further reduce the training budget.

## Conclusions

We have developed BoltzDock, a new numerical strategy that makes Boltz-2-informed compound scoring computationally accessible for ultra-large virtual screening. We have shown that BoltzDock yields billion-compound rankings on a daily basis, while providing enrichments at the top fraction of the ranking that are 3-fold higher than conventional docking. The AmpC demonstration shows that this approach can prioritize 1.47 billion compounds in less than one day, while retaining a substantial enrichment advantage over models trained on docking. These findings motivate prospective testing of BoltzDock-prioritized compounds to determine both the hit rates and chemical novelty of the resulting shortlists. More broadly, the strategy provides means to apply increasingly informative scoring methods to ultra-large libraries without requiring their exhaustive evaluation.

## Software and Data Availability

The BoltzDock and BetterNN source codes, together with installation instructions, computational settings and analysis scripts will be made available. The original screening libraries and experimental activity data were obtained from the Large-Scale Docking database (https://lsd.docking.org/) [Hall2025]. The processed datasets, molecular scores, surrogate-model predictions and numerical data underlying the figures and tables will also be provided. The predicted BoltzDock consensus scores and corresponding ZINC identifiers for all 1,468,863,695 entries of the AmpC screening library along with a ranked list of the top 1% of the library (14,688,636 entries) including their molecular structures in SMILES format will be made available to facilitate prospective experimental validation of the virtual screening methodology.

## Author Contributions

G.S.and M.C. designed research; A.L. combined Boltz-2 with UniDock to obtain BoltzDock; K.K. built and trained the neural network to obtain a BoltzDock ultra-efficient surrogate; A.L. and K.K. performed research; A.L., K.K., G.S, and M.C. analyzed data; G.S. and M.C. wrote the paper.

## Acknowledgments

This work received funding from the European Union’s Horizon 2020 Research and Innovation Program under Marie Sklodowska-Curie Grant Agreement 956314 [ALLODD] and the Interdisciplinary Thematic Institute SysChem via the IdEx Unistra (ANR-10-IDEX-0002) within the program Investissement d’Avenir. The authors gratefully acknowledge the computational resources provided by the ROMEO Regional Computing Center (ROMEO 2025, Université de Reims Champagne-Ardenne, France).

## Supporting Information

**Table S1.**
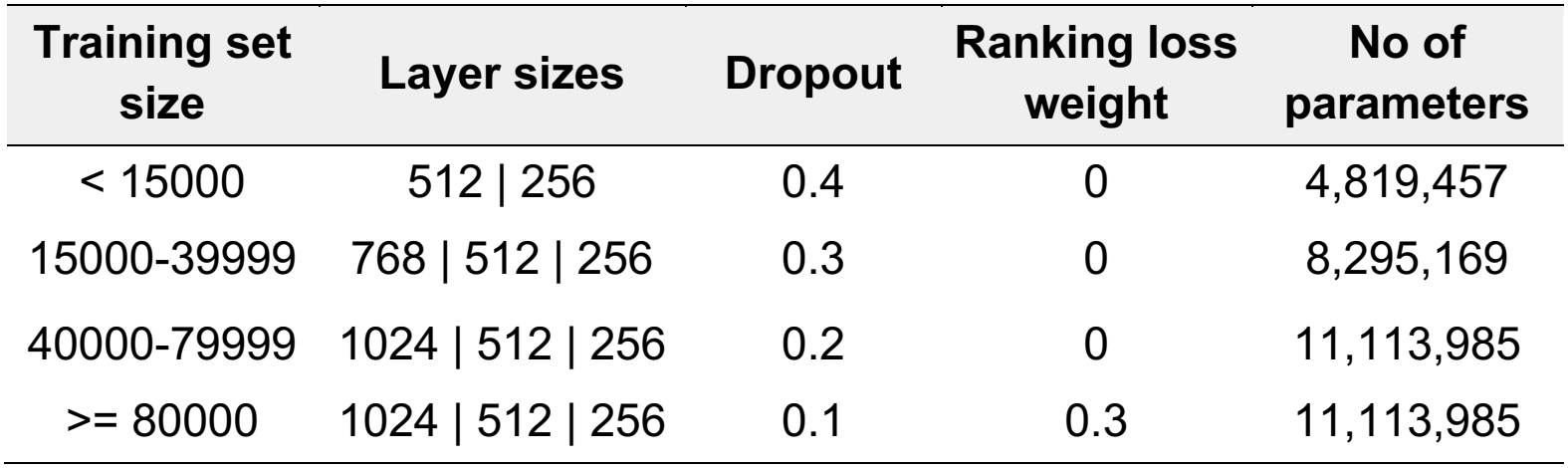
BetterNN Configuration by Training Set Size.

**Table S2.** Relative enrichment of Boltz-like scoring (Boltz-2, BoltzDock and BoltzDock Cons) over docking (Vina and UniDock) averaged over six **100k** mixed-in LSD datasets; see Figure 2A in *Main Text*. The last two rows show the relative enrichment of Boltz-2 over BoltzDock with and w/o consensus. Median values over the six datasets are given.

|  | **@1%** | **@2%** | **@5%** | **@10%** | **@20%** | **@50%** |
|---|---|---|---|---|---|---|
| **Boltz-2/Vina** | 3,2 | 2,6 | 1,9 | 1,5 | 1,4 | 1,2 |
| **Boltz-2/UniDock** | 3,0 | 2,8 | 2,0 | 1,9 | 1,4 | 1,1 |
| **BoltzDock/UniDock** | 1,8 | 2,2 | 1,1 | 1,2 | 1,0 | 1,1 |
| **BoltzDock Cons/UniDock** | 3,2 | 3,2 | 1,5 | 1,3 | 1,2 | 1,1 |
| **Boltz-2/BoltzDock** | 1,7 | 1,2 | 1,8 | 1,6 | 1,4 | 1,0 |
| **Boltz-2/BoltzDock Cons** | 0,9 | 0,9 | 1,4 | 1,4 | 1,1 | 1,0 |

**Table S3.** Relative enrichment of BoltzDock Consensus over Uni-Dock at six **1M** mixed-in LSD datasets; see Fig. 2B in *Main Text*.

| **EF@** | **ADRA2B** | **CNR1** | **DRD4** | **MTR1A** | **SC6A4** | **SGMR2** | **median** |
|---|---|---|---|---|---|---|---|
| **1%** | 4,50 | 1,00 | 1,20 | N/A | N/A | 5,00 | 2,9 |
| **2%** | 5,00 | 0,83 | 1,43 | N/A | 4,00 | 5,00 | 4,0 |
| **5%** | 1,63 | 1,29 | 1,30 | 3,00 | 3,67 | 3,30 | 2,3 |
| **10%** | 1,07 | 0,91 | 0,96 | 1,00 | 1,71 | 2,90 | 1,0 |
| **20%** | 1,12 | 1,25 | 0,94 | 0,70 | 2,00 | 2,18 | 1,2 |
| **50%** | 1,00 | 1,00 | 1,21 | 0,85 | 1,18 | 1,23 | 1,1 |

**Table S4.** Relative enrichment (RE) at top 1% by BoltzDock with consensus over its ML surrogate or Uni-Dock at six **1M** mixed-in LSD datasets; see Fig. 6 in *Main Text*. Note that RE@1% is listed as N/A in MTR1A because direct BoltzDock scoring prioritized no true inhibitor in the top 1% with this dataset, which precludes the comparison with other methods.

| **RE @1%** | **BoltzDock/ML** | **ML/Uni-Dock** | **BoltzDock/Uni-Dock** |
|---|---|---|---|
| ADRA2B | 1,8 | 2,5 | 4,5 |
| CNR1 | 1,6 | 0,6 | 1 |
| DRD4 | 2,7 | 0,4 | 1,2 |
| MTR1A | N/A | N/A | N/A |
| SC6A4 | 0,8 | N/A | N/A |
| SGMR2 | 1,1 | 4,5 | 5 |
| median | 1,6 | 1,6 | 2,9 |

**Table S5.** AmpC enrichment at 1M and 10M mixed-in libraries. Enrichment factors (EFs) are reported at the indicated top-ranked fractions for UniDock, BoltzDock, BoltzDock Cons, and Surrogate @0.98. The 1M and 10M libraries contain 999,754 and 9,988,526 molecules, respectively, with 291 known binders in each library. EF = (hits/k)/(A/N), where hits is the number of binders recovered among the top k molecules, A is the total number of binders, N is the library size, and k = floor(N × x), with x denoting the selected fraction. Values in parentheses indicate recovered binder counts. Surrogate EFs and binder counts are reported as mean ± standard deviation across ten random seeds. For the surrogate models, training compounds were selected by cluster-stratified sampling, with known inhibitors eligible for selection.

| **Cutoff** | **UniDock 1M** | **BoltzDock 1M** | **BoltzDock Cons 1M** | **Surrogate @0.98 1M** | **UniDock 10M** | **BoltzDock 10M** | **BoltzDock Cons 10M** | **Surrogate @0.98 10M** |
|---|---|---|---|---|---|---|---|---|
| **0.01%** | 0.00 (0) | 69.41 (2) | 34.70 (1) | 48.6 ± 38.6 (1.4 ± 1.1) | 0.00 (0) | 34.39 (1) | 34.39 (1) | 51.6 ± 41.4 (1.5 ± 1.2) |
| **0.02%** | 0.00 (0) | 51.79 (3) | 34.53 (2) | 39.7 ± 34.6 (2.3 ± 2.0) | 0.00 (0) | 34.38 (2) | 34.38 (2) | 49.8 ± 24.8 (2.9 ± 1.4) |
| **0.05%** | 0.00 (0) | 61.96 (9) | 55.08 (8) | 42.7 ± 35.9 (6.2 ± 5.2) | 0.00 (0) | 20.62 (3) | 61.86 (9) | 41.2 ± 18.2 (6.0 ± 2.6) |
| **0.10%** | 0.00 (0) | 51.59 (15) | 61.90 (18) | 44.0 ± 26.9 (12.8 ± 7.8) | 3.44 (1) | 24.06 (7) | 58.42 (17) | 37.8 ± 18.1 (11.0 ± 5.3) |
| **0.20%** | 1.72 (1) | 55.00 (32) | 56.72 (33) | 41.6 ± 22.2 (24.2 ± 12.9) | 1.72 (1) | 41.24 (24) | 54.98 (32) | 38.1 ± 18.6 (22.2 ± 10.8) |
| **0.50%** | 1.37 (2) | 41.24 (60) | 45.37 (66) | 36.9 ± 17.2 (53.7 ± 25.0) | 2.75 (4) | 33.68 (49) | 41.24 (60) | 34.6 ± 12.1 (50.4 ± 17.7) |
| **1%** | 1.37 (4) | 29.90 (87) | 34.71 (101) | 29.5 ± 10.5 (85.9 ± 30.6) | 2.75 (8) | 27.49 (80) | 31.62 (92) | 29.2 ± 9.1 (84.9 ± 26.5) |
| **2%** | 2.06 (12) | 21.13 (123) | 22.68 (132) | 21.9 ± 4.5 (127.7 ± 26.4) | 3.26 (19) | 18.73 (109) | 23.20 (135) | 21.9 ± 5.2 (127.6 ± 30.5) |
| **5%** | 3.02 (44) | 12.10 (176) | 13.47 (196) | 13.2 ± 1.3 (192.4 ± 18.8) | 3.37 (49) | 11.27 (164) | 12.51 (182) | 13.0 ± 1.6 (189.8 ± 23.8) |
| **10%** | 2.65 (77) | 7.53 (219) | 8.01 (233) | 8.1 ± 0.4 (235.3 ± 11.0) | 3.16 (92) | 6.63 (193) | 7.63 (222) | 8.0 ± 0.6 (233.1 ± 16.3) |
| **20%** | 2.30 (134) | 4.26 (248) | 4.45 (259) | 4.6 ± 0.1 (267.6 ± 4.1) | 2.68 (156) | 3.93 (229) | 4.26 (248) | 4.6 ± 0.1 (265.9 ± 7.6) |
| **50%** | 1.66 (242) | 1.95 (284) | 1.96 (285) | 2.0 ± 0.0 (286.7 ± 2.0) | 1.70 (247) | 1.87 (272) | 1.92 (279) | 2.0 ± 0.0 (286.4 ± 3.4) |

**Table S6.** Number of true AmpC binders prioritized at different fractions of the hit list by BoltzDock surrogate. These results were obtained by screening 1M (top) and 10M (bottom) datasets extracted from the AmpC library with mixed-in actives. All values are means ± 1 SD over ten independent runs (training+inference). EF_max_ is the theoretically maximum enrichment. Unlike the models in Figure 9 and Table S5, these models were trained on compounds sampled uniformly at random, with all known inhibitors excluded from training but retained for evaluation.

| **Cutoff** | **Molecules screened** | **Binders recovered** | **EF** | **EF<sub>max</sub>** |
|---|---|---|---|---|
| **1M library (N = 999,754);<br>291 binders;<br>499 training molecules** |  |  |  |  |
| **0.01%** | 99 | 0.8 ± 0.6 | 27.8 ± 21.9 | 3436* |
| **0.10%** | 999 | 8.9 ± 8.5 | 30.6 ± 29.2 | 1001 |
| **1%** | 9,997 | 72.6 ± 34.9 | 25.0 ± 12.0 | 100 |
| **5%** | 49,987 | 177.0 ± 32.2 | 12.2 ± 2.2 | 20 |
| **10M library (N = 9,988,526);<br>291 binders;<br>998 training molecules** |  |  |  |  |
| **0.01%** | 998 | 1.6 ± 1.8 | 55.0 ± 61.1 | 10,009 |
| **0.10%** | 9,988 | 13.4 ± 9.1 | 46.1 ± 31.1 | 1000 |
| **1%** | 99,885 | 86.9 ± 26.5 | 29.9 ± 9.1 | 100 |
| **5%** | 499,426 | 192.4 ± 20.4 | 13.2 ± 1.4 | 20 |

**Table S7.** Number of true AmpC binders at different fractions of the final ranking by BoltzDock surrogates. These results were obtained by screening the entire AmpC library (1.47B) at training budgets from 1,000 to 1M molecules. All values are means ± 1 SD over ten independent runs (training+inference). EF_max_ is the theoretically maximum enrichment. The data correspond to Figure 10 (solid lines) in *Main Text*.

| **Cutoff** | **Molecules screened** | **Binders recovered** | **EF** | **EF<sub>max</sub>** |
|---|---|---|---|---|
| **1.47B library N = 1,468,863,695; 286 binders** |  |  |  |  |
| **1k training molecules** |  |  |  |  |
| **0.01%** | 146,886 | 0.9 ± 0.6 | 31.5 ± 19.8 | 10,000 |
| **0.10%** | 1,468,863 | 12.1 ± 6.8 | 42.3 ± 23.8 | 1000 |
| **1%** | 14,688,636 | 82.5 ± 21.1 | 28.8 ± 7.4 | 100 |
| **5%** | 73,443,184 | 189.7 ± 16.0 | 13.3 ± 1.1 | 20 |
| **10k training molecules** |  |  |  |  |
| **0.01%** | 146,886 | 1.6 ± 0.8 | 55.9 ± 29.5 | 10,000 |
| **0.10%** | 1,468,863 | 14.0 ± 5.1 | 49.0 ± 17.9 | 1000 |
| **1%** | 14,688,636 | 99.4 ± 13.0 | 34.8 ± 4.6 | 100 |
| **5%** | 73,443,184 | 216.7 ± 7.6 | 15.2 ± 0.5 | 20 |
| **100k training molecules** |  |  |  |  |
| **0.01%** | 146,886 | 2.0 ± 1.6 | 69.9 ± 54.7 | 10,000 |
| **0.10%** | 1,468,863 | 12.4 ± 4.7 | 43.4 ± 16.6 | 1000 |
| **1%** | 14,688,636 | 91.0 ± 10.0 | 31.8 ± 3.5 | 100 |
| **5%** | 73,443,184 | 206.2 ± 8.0 | 14.4 ± 0.6 | 20 |
| **1M training molecules** |  |  |  |  |
| **0.01%** | 146,886 | 0.7 ± 0.8 | 24.5 ± 28.8 | 10,000 |
| **0.10%** | 1,468,863 | 10.3 ± 3.4 | 36.0 ± 11.8 | 1000 |
| **1%** | 14,688,636 | 107.4 ± 11.6 | 37.6 ± 4.0 | 100 |
| **5%** | 73,443,184 | 219.8 ± 6.8 | 15.4 ± 0.5 | 20 |

**Table S8.** Number of true AmpC binders at different fractions of the final ranking by UniDock surrogates. The results were obtained by screening the entire AmpC library (1.47B) at training budgets from 1,00 to 1M molecules. Numerical values are means ± 1 SD over ten independent runs (training+inference). EF_max_ is the theoretically maximum enrichment. Data correspond to Figure 10 (dashed lines) in *Main Text*.

| **Cutoff** | **Molecules screened** | **Binders recovered** | **EF** | **EF_max** |
|---|---|---|---|---|
| **1.47B library (N = 1,468,863,695); 286 binders** |  |  |  |  |
| **100 training molecules** |  |  |  |  |
| **0.01%** | 146,886 | 0.0 ± 0.0 | 0.0 ± 0.0 | 10,000 |
| **0.10%** | 1,468,863 | 1.2 ± 2.4 | 4.2 ± 8.4 | 1,000 |
| **1%** | 14,688,636 | 19.6 ± 17.4 | 6.9 ± 6.1 | 100 |
| **5%** | 73,443,184 | 81.6 ± 42.4 | 5.7 ± 3.0 | 20 |
| **1k training molecules** |  |  |  |  |
| **0.01%** | 146,886 | 0.0 ± 0.0 | 0.0 ± 0.0 | 10,000 |
| **0.10%** | 1,468,863 | 0.5 ± 0.7 | 1.7 ± 2.5 | 1,000 |
| **1%** | 14,688,636 | 13.1 ± 4.4 | 4.6 ± 1.5 | 100 |
| **5%** | 73,443,184 | 70.4 ± 12.1 | 4.9 ± 0.8 | 20 |
| **10k training molecules** |  |  |  |  |
| **0.01%** | 146,886 | 0.0 ± 0.0 | 0.0 ± 0.0 | 10,000 |
| **0.10%** | 1,468,863 | 0.6 ± 0.7 | 2.1 ± 2.4 | 1,000 |
| **1%** | 14,688,636 | 12.5 ± 3.9 | 4.4 ± 1.4 | 100 |
| **5%** | 73,443,184 | 64.6 ± 5.6 | 4.5 ± 0.4 | 20 |
| **100k training molecules** |  |  |  |  |
| **0.01%** | 146,886 | 0.0 ± 0.0 | 0.0 ± 0.0 | 10,000 |
| **0.10%** | 1,468,863 | 0.0 ± 0.0 | 0.0 ± 0.0 | 1,000 |
| **1%** | 14,688,636 | 6.8 ± 3.0 | 2.4 ± 1.1 | 100 |
| **5%** | 73,443,184 | 52.2 ± 8.4 | 3.6 ± 0.6 | 20 |
| **1M training molecules** |  |  |  |  |
| **0.01%** | 146,886 | 0.0 ± 0.0 | 0.0 ± 0.0 | 10,000 |
| **0.10%** | 1,468,863 | 0.0 ± 0.0 | 0.0 ± 0.0 | 1,000 |
| **1%** | 14,688,636 | 4.0 ± 2.1 | 1.4 ± 0.7 | 100 |
| **5%** | 73,443,184 | 53.1 ± 4.4 | 3.7 ± 0.3 | 20 |

**Table S9.** Experimental-panel ROC-AUC across training budgets. All methods were evaluated on the same 1,425 compounds.

| **Training compounds** | **ROC-AUC, Ki <400 µM** | **ROC-AUC, Ki <40 µM** | **ROC-AUC, Ki <10 µM** |
|---|---|---|---|
| DOCK reference | 0.760 | 0.760 | 0.799 |
| 100 | 0.672 ± 0.036 | 0.768 ± 0.069 | 0.793 ± 0.085 |
| 500 | 0.721 ± 0.030 | 0.809 ± 0.046 | 0.818 ± 0.066 |
| 1,000 | 0.732 ± 0.022 | 0.824 ± 0.049 | 0.825 ± 0.068 |
| 5,000 | 0.749 ± 0.011 | 0.868 ± 0.018 | 0.898 ± 0.016 |
| 10,000 | 0.754 ± 0.008 | 0.880 ± 0.018 | 0.915 ± 0.013 |
| 50,000 | 0.755 ± 0.008 | 0.902 ± 0.008 | 0.944 ± 0.013 |
| 100,000 | 0.764 ± 0.015 | 0.899 ± 0.010 | 0.942 ± 0.011 |
| 500,000 | 0.785 ± 0.016 | 0.905 ± 0.012 | 0.951 ± 0.015 |
| 1,000,000 | 0.787 ± 0.012 | 0.903 ± 0.012 | 0.943 ± 0.013 |

**Table S10.** Probe-based prediction of the minimum training budget for seven 1M-compound libraries. Probe ROC-AUC measures how well a surrogate trained on 1,000 compounds identifies the top-scored 100 compounds by BoltzDock consensus in the top 0.01% of the ranking. Six LSD targets were used for calibration; AmpC was held out for testing. “Fit value” is the predicted number of training compounds; “Measured N_train_” is the minimum budget that met the 0.98 ROC-AUC criterion using known binders. Predicted and measured budgets are also reported by order of magnitude.

| **Dataset** | **Role** | **Probe AUC** | **Predicted category** | **Fit value** | **Measured N<sub>train</sub>** | **Measured category** |
|---|---|---|---|---|---|---|
| DRD4 | calibration | 0.976 | 1 k | 544 | 299 | 1 k |
| ADRA2B | calibration | 0.960 | 1 k | 673 | 1,499 | 1 k |
| SGMR2 | calibration | 0.933 | 1 k | 953 | 1,999 | 1 k |
| SC6A4 | calibration | 0.930 | 1 k | 985 | 499 | 1 k |
| AmpC | blind test | 0.887 | 1 k | 1,729 | 499 | 1 k |
| MTR1A | calibration | 0.770 | 10 k | 7,838 | 4,998 | 10 k |
| CNR1 | calibration | 0.556 | 100 k | 124,340 | 149,989 | 100 k |

**Table S11.** Decision rule to estimate an initial training budget for the screening of the entire ultra-large library.

| **pAUC top 0.01%<br>(~1000 labels)** | **Suggested initial training budget for ultra-large virtual screening** |
|---|---|
| pAUC ≥ 0.85 | ~1 k, 0.1% of a 1 M library |
| 0.65 ≤ pAUC < 0.85 | ~10 k, 1% |
| 0.45 ≤ pAUC < 0.65 | ~100 k, 10% |
| pAUC < 0.45 | ~1 M; a probe of 10M or more could be used to do experiments before deciding on the budget for ultra-large prospective VS campaign |

---

**Figure S1.**
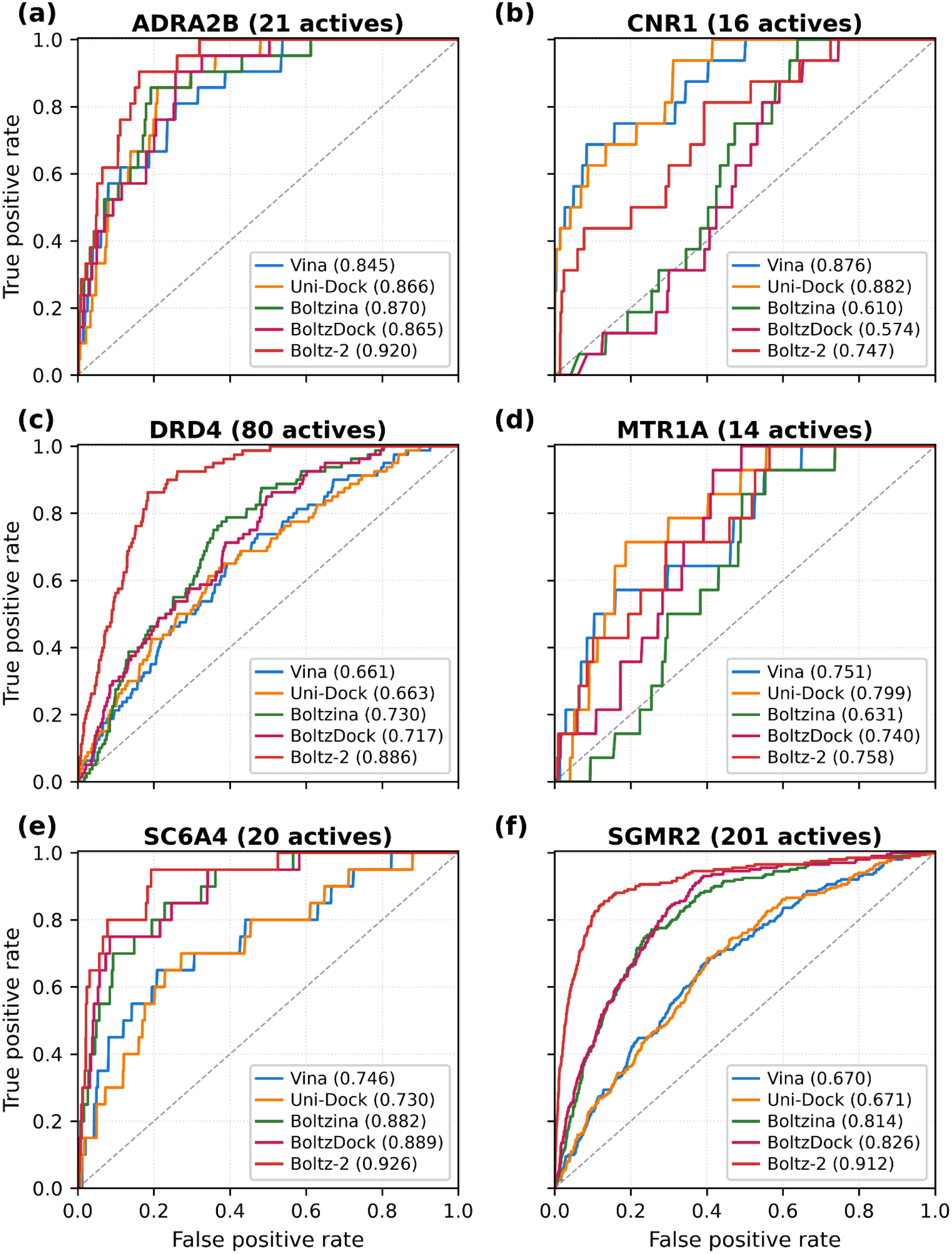
ROC curves for six **100K** datasets from LSD with mixed-in active compounds in a random background. The Boltz-2 results are shown in red. Docking results by AutoDock Vina and UniDock are shown in blue and orange, respectively. Boltz-like results, i.e. Boltzina and BoltzDock, are shown in green and magenta, respectively. Corresponding ROC-AUC values for Boltz-2, Vina and UniDock are given in Table 2 of *Main Text*.

**Figure S2.**
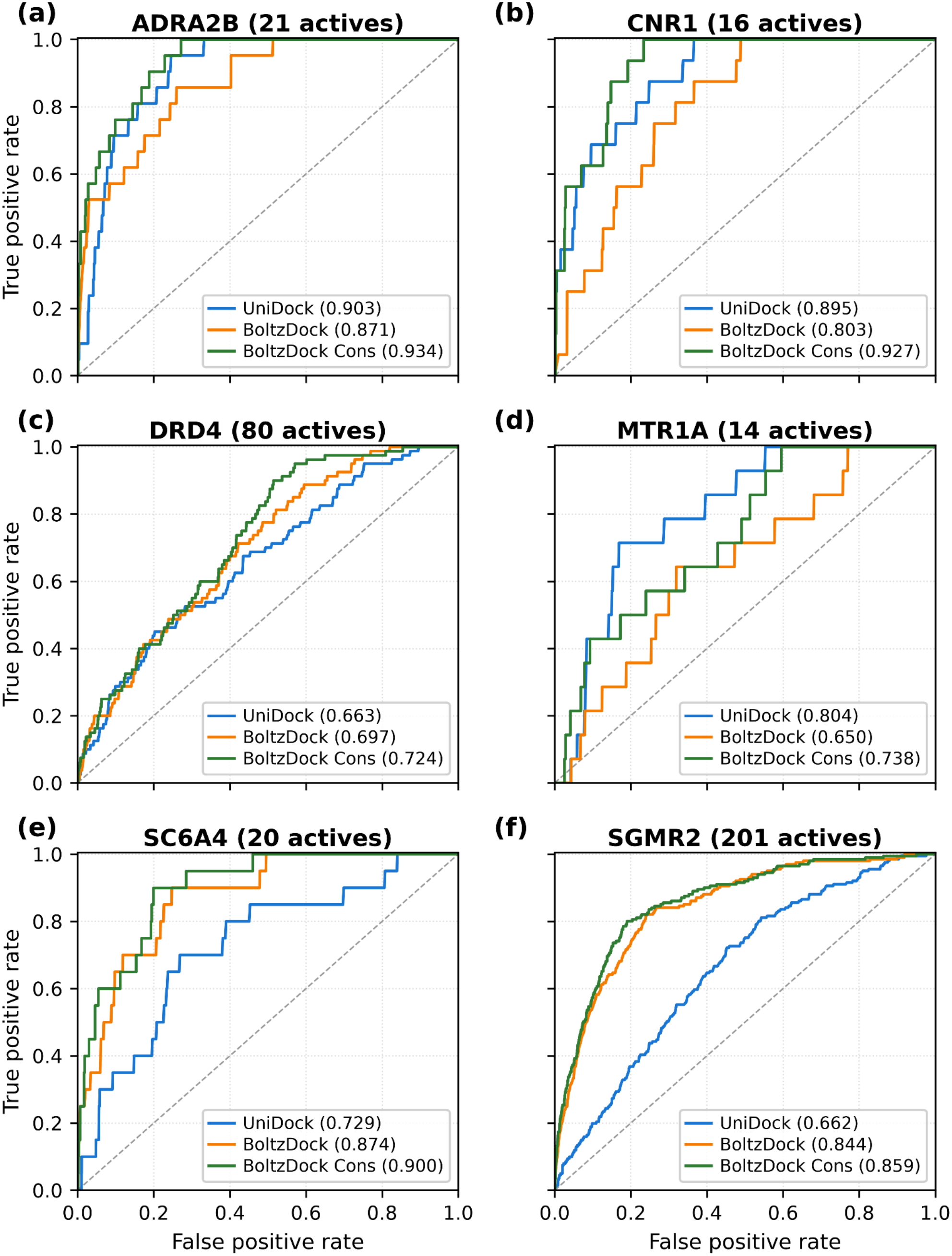
ROC curves for six **1M** datasets from LSD with mixed-in active compounds in a random background. Results for UniDock, BoltzDock, and BoltzDock with consensus (BoltzDock Cons) are shown in blue, orange and green, respectively. For ROC-AUC values, see Table 4 in *Main Text*.

**Figure S3.**
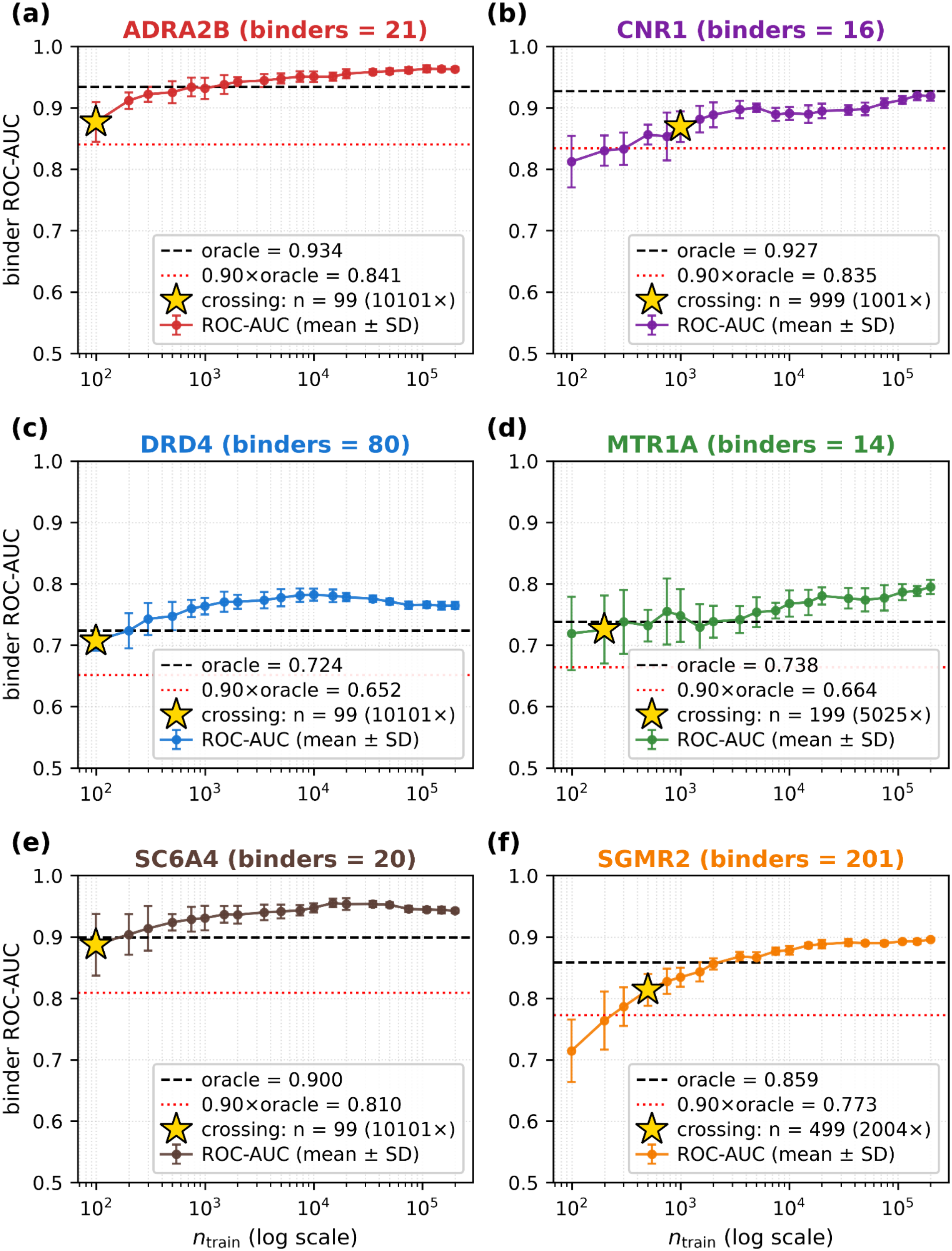
Surrogate ROC-AUC vs. training-set size on the BoltzDock-1M libraries. (a) ADRA2B, (b) CNR1, (c) DRD4, (d) MTR1A, (e) SC6A4, (f) SGMR2 (number of known binders in parentheses). Points: mean over 10 BetterNN runs; error bars: ±1 SD. Black dashed line: oracle (ROC-AUC of the BoltzDock consensus score); red dotted line: **0.90** × oracle. Gold star: smallest n_train_ at which mean − SD stays above the threshold for all larger budgets, with the acceleration factor 10⁶/n_train_ in parentheses.

**Figure S4.**
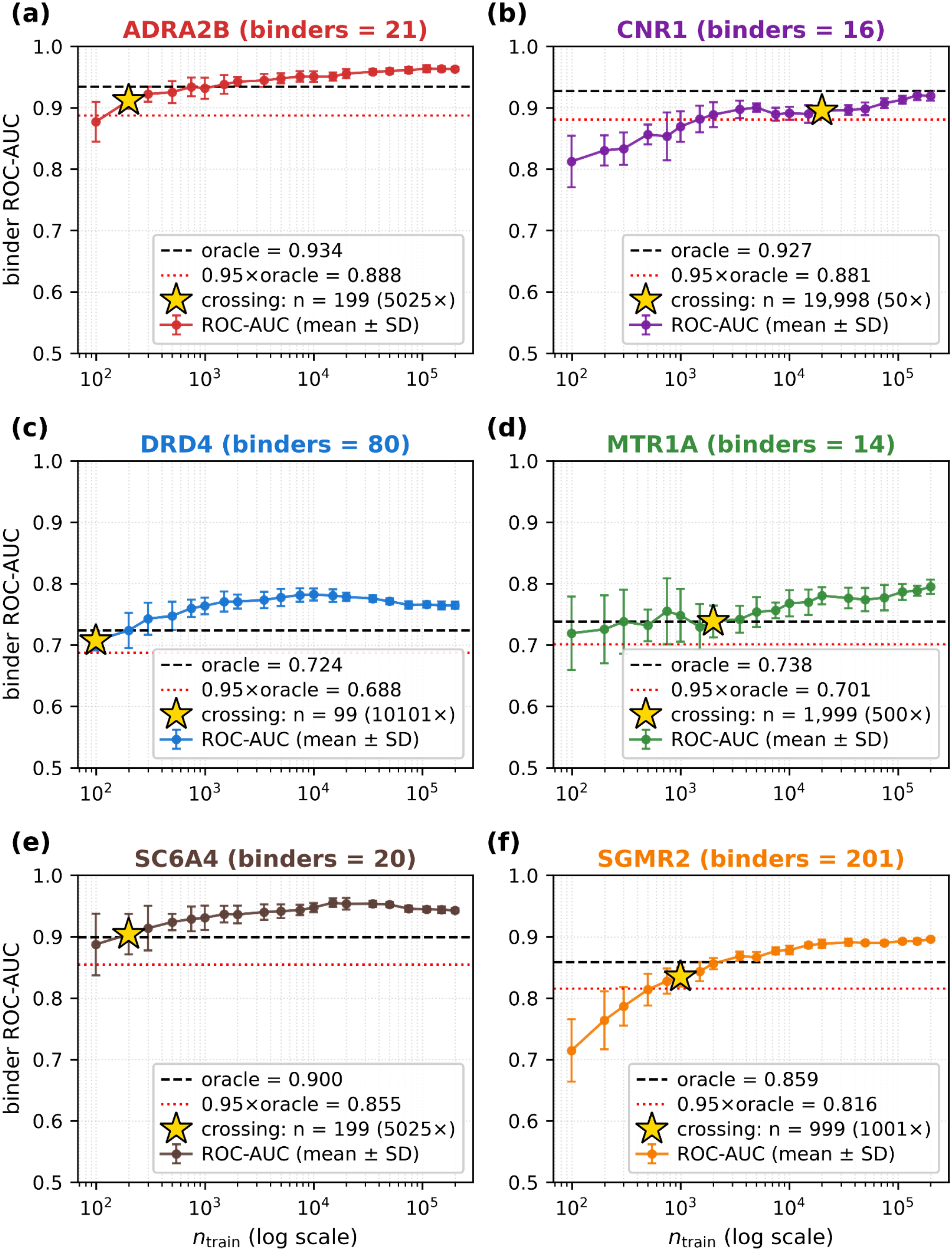
Surrogate ROC-AUC vs. training-set size on the BoltzDock-1M libraries. (a) ADRA2B, (b) CNR1, (c) DRD4, (d) MTR1A, (e) SC6A4, (f) SGMR2 (number of known binders in parentheses). Points: mean over 10 BetterNN runs; error bars: ±1 SD. Black dashed line: oracle (ROC-AUC of the BoltzDock consensus score); red dotted line: 0.95 × oracle. Gold star: smallest n_train_ at which mean − SD stays above the threshold for all larger budgets, with the acceleration factor 10⁶/n_train_ in parentheses.

**Figure S5.**
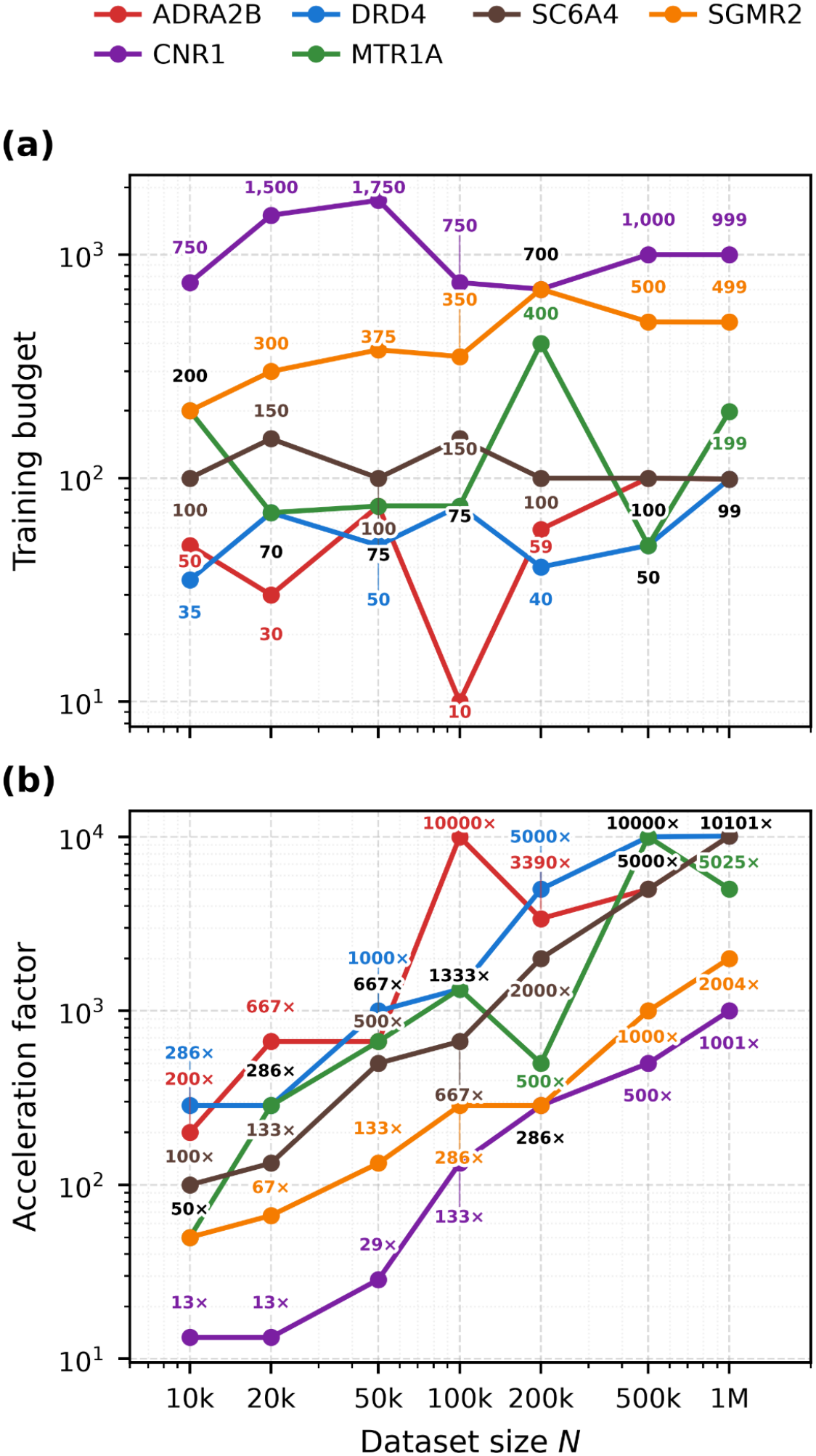
Scaling laws at 90% of the original oracle ROC-AUC. On top, the minimum training budget is shown as a function of the library size. This budget corresponds to the number of direct BoltzDock evaluations for training a surrogate model to reach acceptable accuracy. On bottom, the corresponding accelerations obtained by the surrogate model predictions are given; see Eq.6 in *Methods*. Results are shown for six LSD targets with 1M mixed-in datasets.

**Figure S6.**
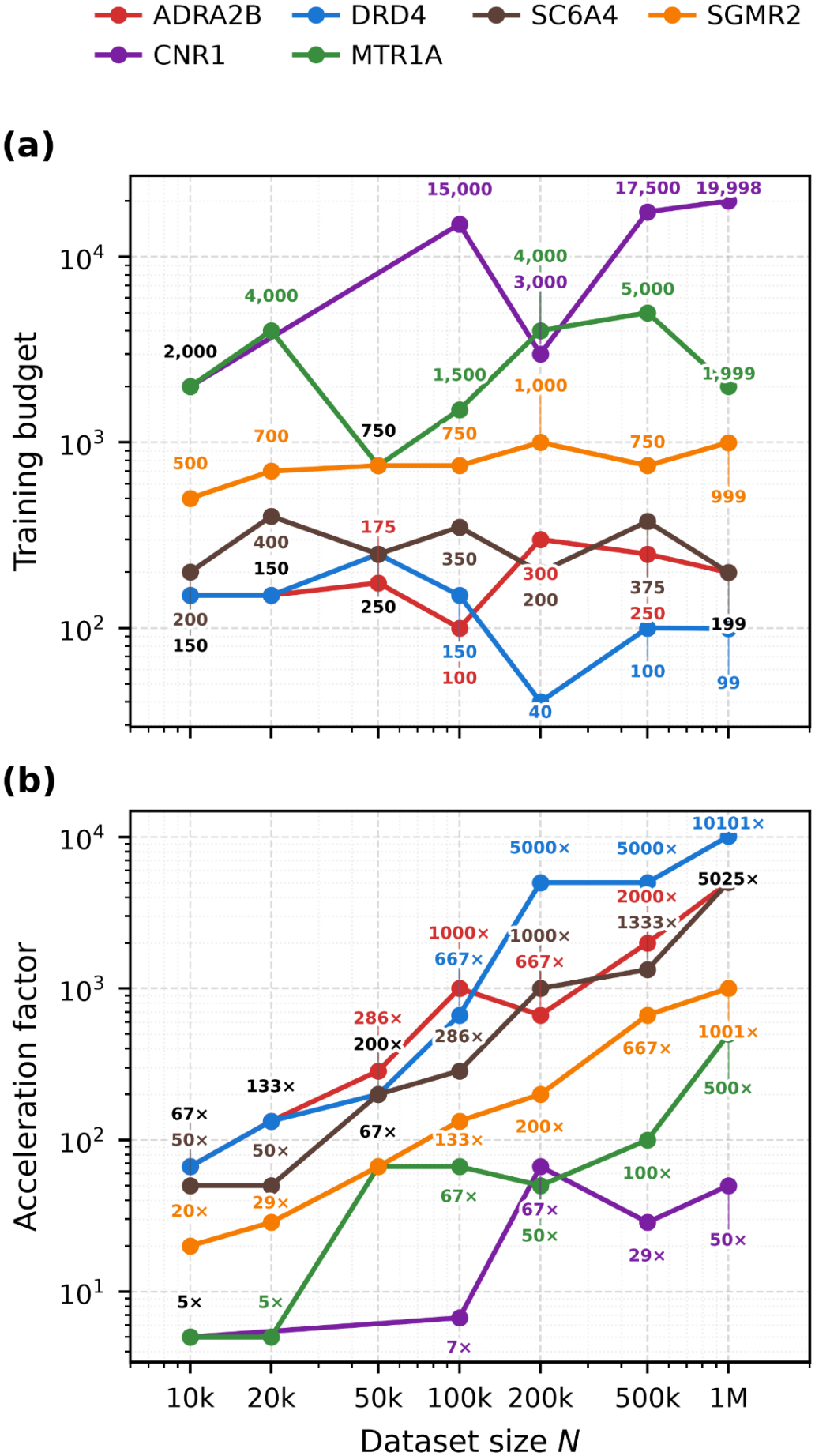
Scaling laws at 95% of the original oracle ROC-AUC. On top, the minimum training budget is shown as a function of the library size. This budget corresponds to the number of direct BoltzDock evaluations for training a surrogate model to reach acceptable accuracy (**95**% of the original oracle ROC-AUC). On bottom, the corresponding accelerations obtained by the surrogate model predictions are given; see Eq.6 in *Methods*. Results are shown for six LSD targets with 1M mixed-in datasets.

**Figure S7.**
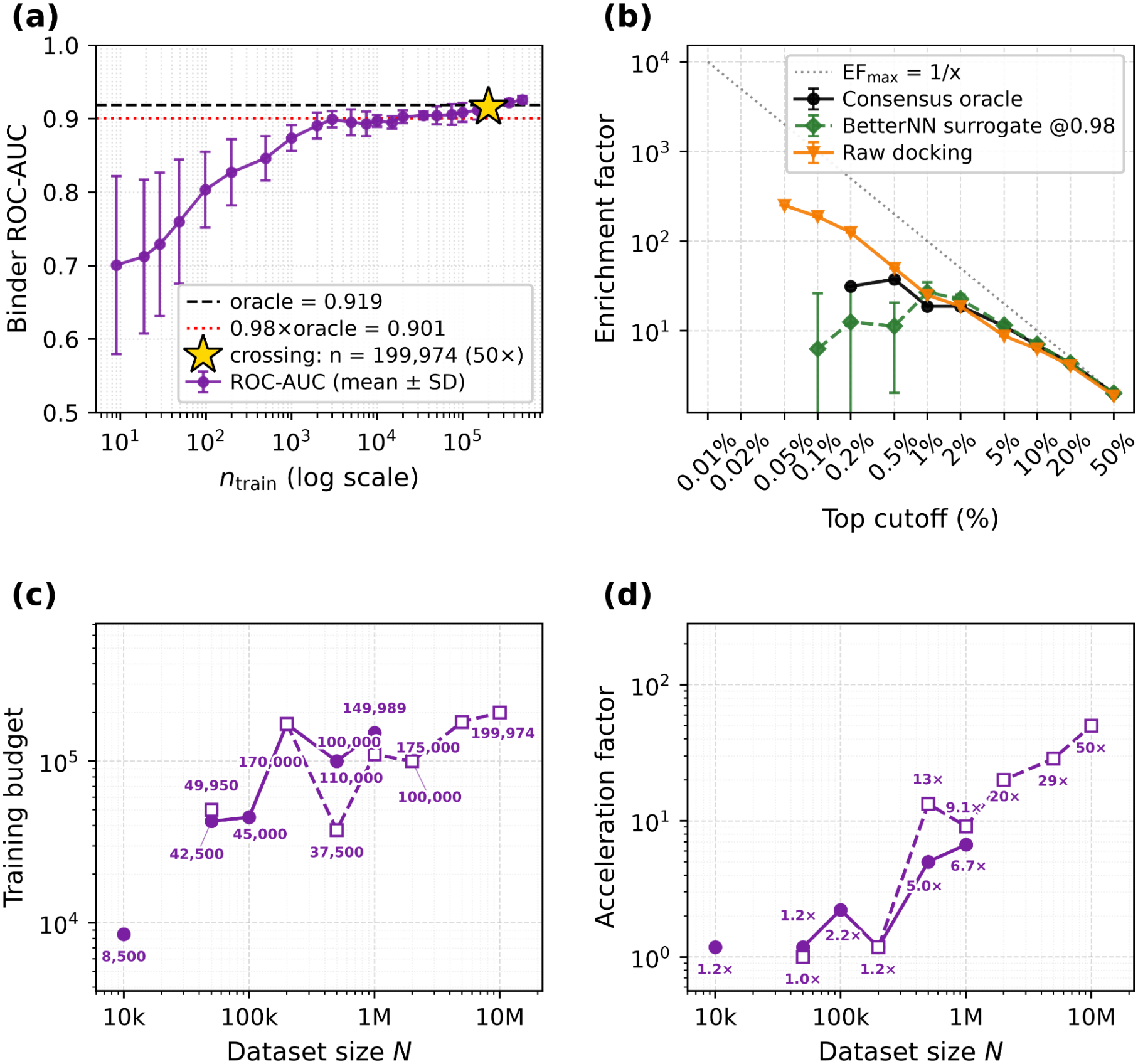
Scaling of one-shot learning for CNR1. (a) ROC-AUC as a function of training-set size for the 10M library (mean ± SD over ten runs). (b) Corresponding enrichment factors for BoltzDock consensus, UniDock and the surrogate trained at the 98% crossing budget. (c) Minimum training budget and (d) acceleration factor as functions of library size for subsets of the independent 1M and 10M screens. Gaps indicate that the 98% criterion was not met at any training budget.

**Figure S8.**
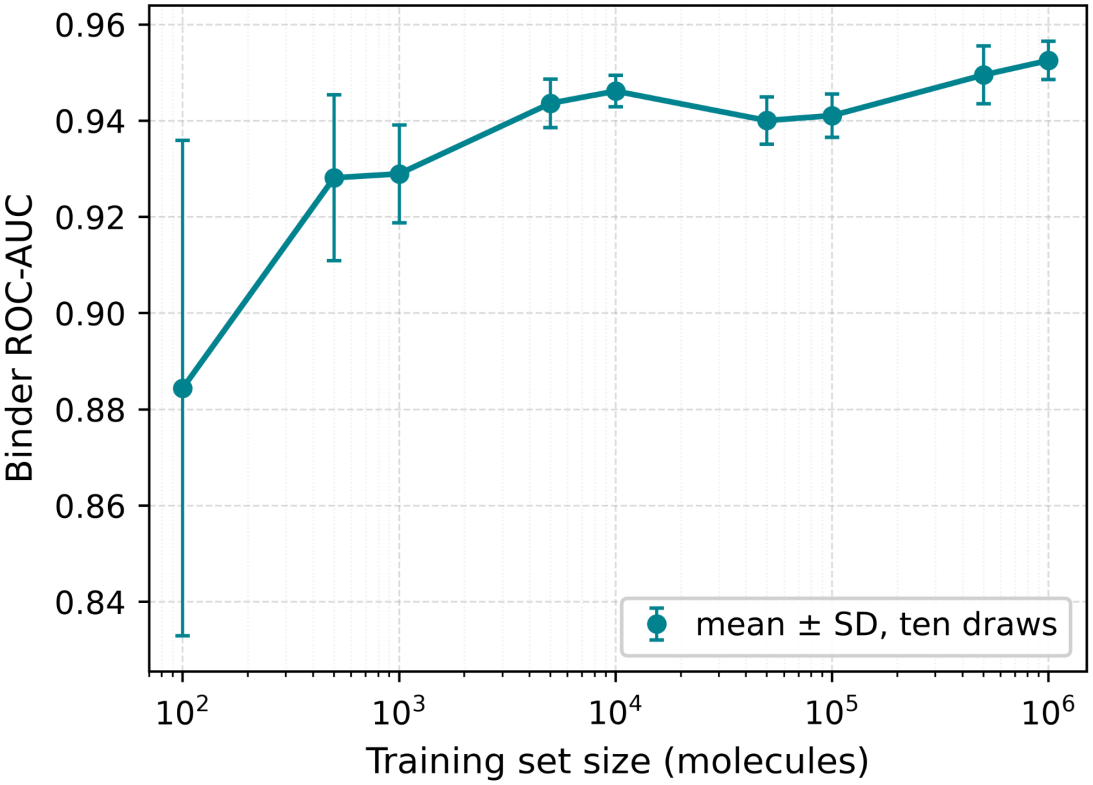
Surrogate-model ROC-AUC on AmpC full-dataset screening as a function of training budget. The results show that at 10,000-compound training the classification ability of the model converges. Error bars correspond to ±1 SD over ten independent draws.

**Figure S9.**
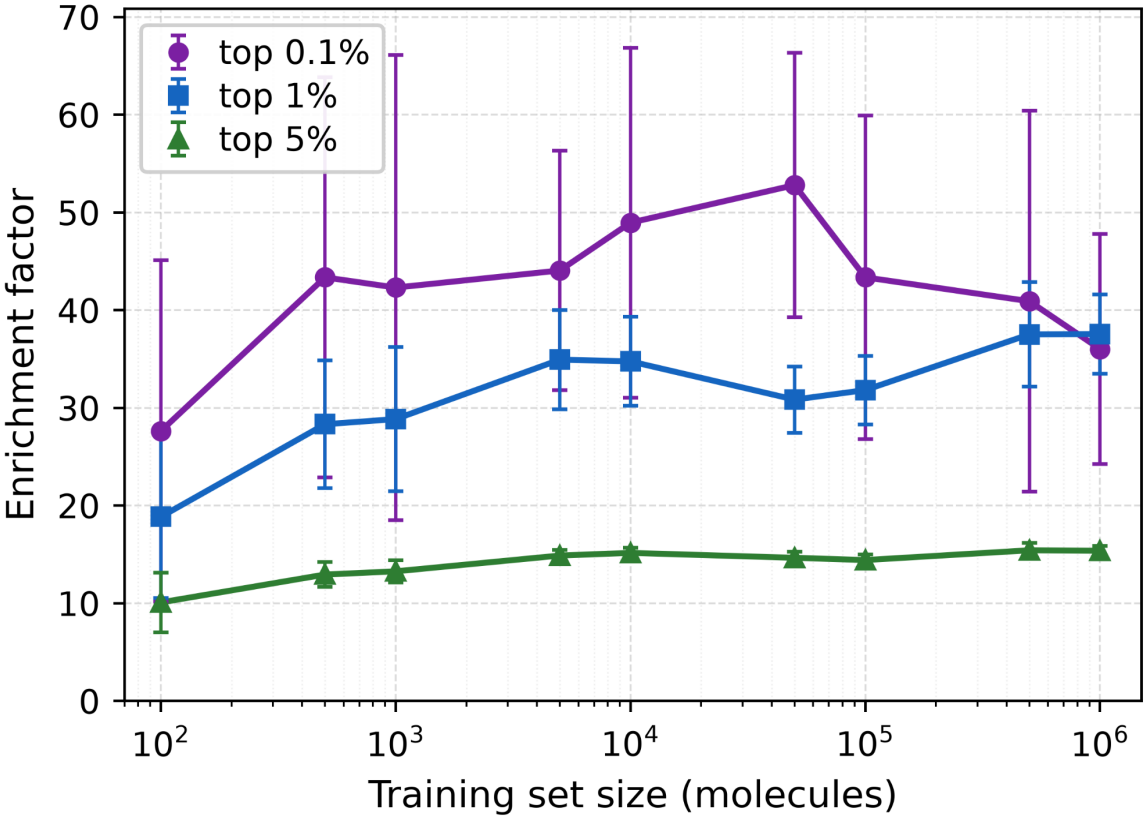
Surrogate-model enrichment factors on AmpC full-dataset screening as a function of training budget. Enrichment factors in the top 0.1% (magenta), 1% (blue), and 5% (green) of the ranking are shown. Error bars correspond to ±1 SD over ten independent draws.

## Notes

### Competing Interest Statement

The authors have declared no competing interest.

